# MetaboDynamics: A Bayesian Approach to Quantifying the Plasticity of Longitudinal Metabolite Abundances

**DOI:** 10.64898/2026.12.10.771662

**Authors:** Katja Danielzik, Kexu Xiang, Dzmitry Mukha, Simo Kitanovski, Verena Jendrossek, Tomer Shlomi, Johann Matschke, Daniel Hoffmann

## Abstract

Intracellular metabolome dynamics, while central to cellular adaptation, is difficult to analyze in high-throughput settings where repeated measurements from the same biological unit are unfeasible. Modern metabolomics enables profiling of metabolite abundance trajectories across conditions and time points, but standard methods of longitudinal analysis are designed for repeated measurements of the same unit and typically focus on shifts in mean abundances, not changes of trajectory shapes. This problem is relevant, e.g. in *in vitro* studies of cancer cells, where each time point requires independent biological replicates and the dynamic response may be driven by transient flux changes rather than sustained shifts in abundance.

We introduce *MetaboDynamics* for the quantification of *plasticity of metabolite abundance* (PMA), a metric capturing the difference in trajectory shape between conditions. By jointly modelling metabolite abundances and cell counts in a hierarchical Bayesian framework, *MetaboDynamics* propagates uncertainty across all levels of inference, allowing uncertainty-aware estimation of PMA, which is particularly important if temporal sampling is sparse and the number of replicates small. *MetaboDynamics* supports uncertainty-aware clustering of metabolites with similar dynamics, probabilistic functional enrichment analysis, and cross-condition comparison of clusters based on both metabolite composition and dynamic similarity.

We applied *MetaboDynamics* to a dataset of nine genetically diverse cancer cell lines exposed to 3 Gy ionizing radiation. While PMA varied substantially across cell lines and metabolic modules, we observed a consistent trend: higher plasticity in nucleotide metabolism was associated with faster resolution of radiation-induced *γ*H2AX foci used here as a surrogate marker of DNA double-strand break (DSB) repair kinetics. This association was most pronounced in nucleotide metabolism, with no comparable consistent pattern observed in other metabolic modules, suggesting a biologically plausible link between dynamic adaptation of nucleotide abundances and the cellular capacity to respond to DNA damage.

*MetaboDynamics* is implemented as R package, freely available on Bioconductor https://bioconductor.org/packages/MetaboDynamics.

**Author summary:** Living cells reorganize their internal chemical processes (metabolism) in response to external challenges, leading to changing quantities of small molecules called metabolites. Measuring many metabolites inside cells simultaneously over time has become technically feasible, but existing statistical tools largely ask only whether average metabolite levels differ between conditions. They are not designed to detect whether the entire time course of a metabolite, how it rises and falls, changes shape in response to a treatment. We developed *MetaboDynamics*, a freely available software package, to fill this gap. It quantifies how much the shape of a metabolite’s time course changes between conditions. We applied *MetaboDynamics* to nine cancer cell lines exposed to ionizing radiation, a treatment used in cancer therapy that damages DNA. Repairing this damage requires large amounts of nucleotides, the molecular building blocks of DNA. We found that cell lines showing greater changes in the time course of nucleotides after irradiation repaired DNA damage more efficiently, a relationship specific to nucleotides and absent in other parts of metabolism. This shows that examining how metabolite time courses change shape, rather than whether average levels shift, can uncover biologically meaningful associations that standard tools miss.

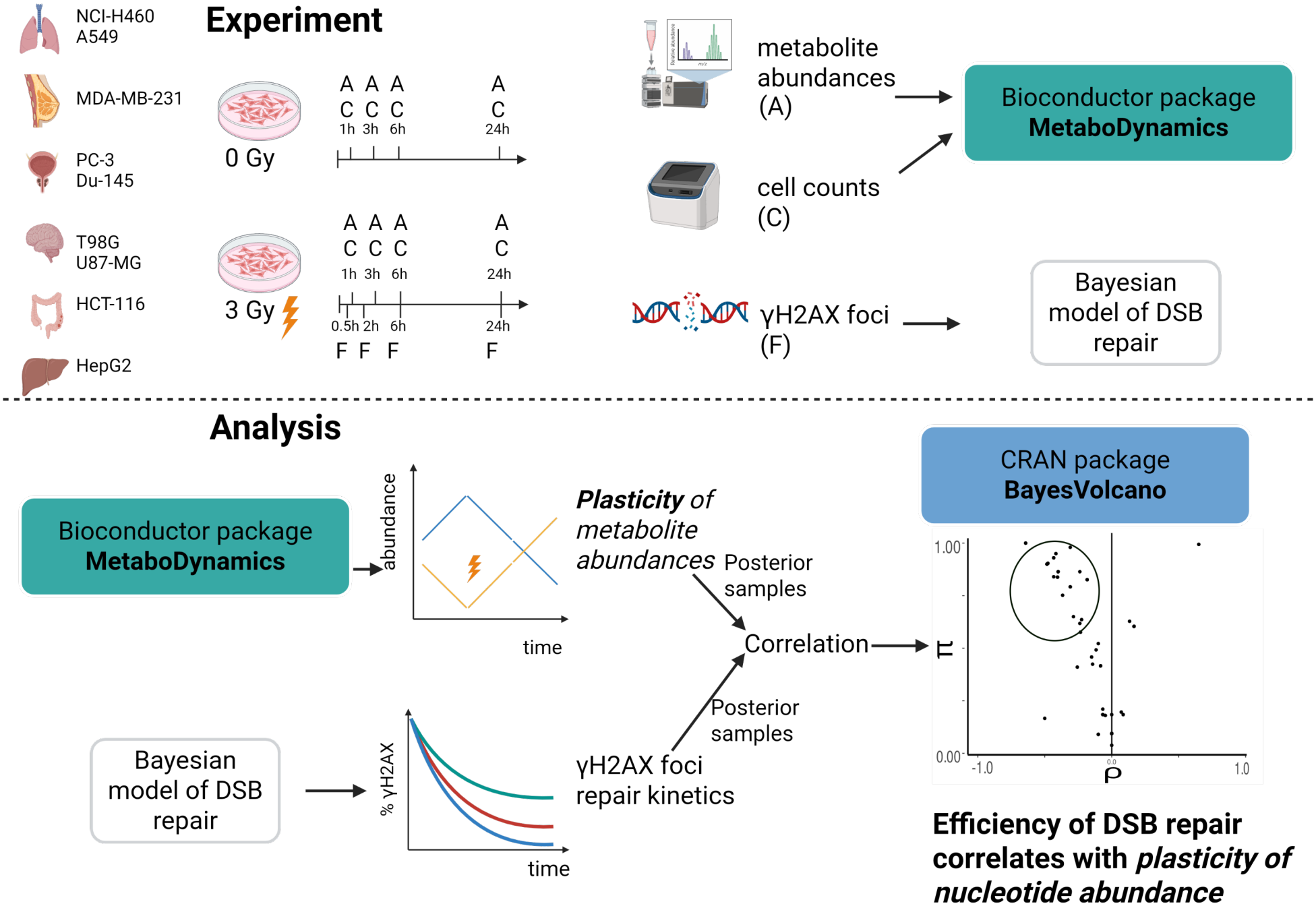

## Introduction

The cellular metabolome is highly dynamic: as internal and external processes perturb the system, it responds by dynamically orchestrating distributions of energy and molecules. This response is crucial for cell fate, and it is therefore not surprising that a perturbed metabolism is a hallmark of many diseases [1], especially cancer [2–6].

Modern metabolomics experiments, e.g. LC-MS [7], can measure abundance values for many metabolites simultaneously, across different conditions, replicates, and time points. This allows us to study a range of metabolomic questions quantitatively. Our focus in this article is on the dynamic response of the metabolome, in particular, how this dynamic response differs between treatments.

To illustrate this aspect with an example, consider a problem from radiation oncology: in radiation therapy, cancer cells are irradiated with ionizing radiation, causing severe DNA damage in these cells [8]. In response to this challenge, cancer cells activate DNA damage response and repair pathways, some of which require nucleotide availability for repair-associated DNA synthesis [9]. Thus, we can formulate the hypothesis that the ability of cells to cope with this challenge by irradiation-induced DNA damage depends on their plasticity of nucleotide metabolism: those cells that are able to adapt more flexibly to the increasing demand for nucleotides show greater changes in nucleotide metabolite dynamics in response to irradiation and faster DNA damage repair.

We have just introduced the term *plasticity* in an intuitive and implicit way that needs to be clarified and operationalized for quantitative evaluation. A more accurate term for our quantity of interest is *plasticity of metabolite abundance* (PMA). The PMA of a metabolite is zero if its abundance trajectory over time does not change shape between treatments (e.g., irradiated vs. non-irradiated), and PMA increases from there with increasing difference in shape of trajectories between treatments.

There are computational tools for analyzing metabolite abundance trajectories over time, including MEBA [10], ASCA [11] (both implemented in MetaboAnalyst [12]), and iCARH [13]. These methods are used in longitudinal studies of human or animal subjects, where measurements are taken at different time points from the same individual.

However, these methods are not well-suited for studies of intracellular metabolism, such as those involving cancer cell lines [14–17], where each time point is typically sampled from independent biological replicates because a full culture well is harvested at each measured time point, making repeated measurements impossible.

Other available statistical tests, primarily mixed ANOVA [18], as implemented in MeTEor [19] and MetaboAnalyst [12], imply that a meaningful biological change between conditions is reflected by a shift in the intercept of the abundance trajectory, which can be sensible in studies of extracellular metabolite abundances (e.g., blood or urine) and detection of biomarkers. However, intracellular abundances can fluctuate in short time frames due to stimuli and resulting flux changes. If only the change in intercept is studied, we miss a key aspect of metabolome dynamics: how the *shape* of the response (the trajectory of metabolite abundances) changes under treatment, which is exactly the *plasticity of metabolite abundance* introduced earlier. The lack of tools to answer these questions was the rationale for developing *MetaboDynamics*.

For exploratory analysis of longitudinal metabolite dynamics, clustering methods and related approaches [12, 19] can provide initial insights into patterns of abundance changes over time. However, these methods treat measured intensities as if they were noise-free observations. In reality, metabolite abundances measured by LC-MS are subject to technical and biological variability, e.g., caused by sample handling, metabolite extraction, or instrumental variability [7]. This uncertainty is not uniform but can vary significantly between metabolites [20]. As a result, treating metabolite abundances as exact values risks misinterpreting noise as biological signal, especially in studies with sparse time points and small replicate numbers, where the signal-to-noise ratio is already low. Thus, a robust analysis has not only to model abundance dynamics, but it must also account for and propagate uncertainty across all levels of inference, which is what *MetaboDynamics* does in a Bayesian framework.

*MetaboDynamics* [21], implemented as a free open-source R/Bioconductor package, (i) quantifies the plasticity of single metabolite abundances trajectories between two or more conditions; (ii) supports uncertainty-aware clustering of metabolites with similar dynamics within one treatment or condition; (iii) performs for such clusters probabilistic over-representation analysis of biological functions (e.g., KEGG modules or custom annotations); (iv) allows quantitative comparison of plasticity between conditions at the cluster level by combining (a) similarity of metabolite composition, and (b) similarity of abundance dynamics between clusters across experimental conditions, enabling detection of both conserved and differing metabolite dynamics in clusters with similar metabolite composition.

In the following, we demonstrate that *MetaboDynamics* estimates of *plasticity of metabolite abundance* are not replaceable by conventional estimates of shift in intercept by mixed ANOVA. We then demonstrate the biological applicability of *MetaboDynamics* to our above formulated hypothesis by investigating whether PMA under irradiation is associated with the resolution kinetics of *γ*H2AX foci, a surrogate marker of radiation-induced DNA double-strand break (DSB) repair. To this end, we applied *MetaboDynamics* to a dataset of nine irradiated cancer cell lines.

## Data

### Irradiated cancer cells

Nine human cancer lines were selected to represent a broad heterogeneity in origin, cancer type, and oncogenic drivers, namely A549 (lung adenocarcinoma), HepG2 (hepatocellular carcinoma), NCI-H460 (lung adenocarcinoma), HCT-116 (colon adenocarcinoma), PC-3 (prostate adenocarcinoma), U-87 MG (glioblastoma), MDA-MB-231 (breast adenocarcinoma), T98G (glioblastoma multiforme), and DU-145 (prostate adenocarcinoma).

Cells were plated 16 h prior to irradiation, and medium was changed at the start of the experiment (0 h). Cell lines were either sham-irradiated (i.e., taken out of the incubator and to the radiation facility but not irradiated) or irradiated with an X-ray dose of 3 Gy. Abundances of up to 296 polar metabolites (relative peak intensities) were measured at four time points post-irradiation: 1 h, 3 h, 6 h, and 24 h. For each condition and time point, two biological replicates were collected. Cells were counted (Casy Cell Counter, Innovatis) in duplicate for each sample in separate wells. All wells for polar metabolite measurement and cell counting were processed in parallel.

The numbers of radiation-induced *γ*H2AX foci were quantified in three biological replicates at 0.5 h, 2 h, 6 h, and 24 h after irradiation with 3 Gy. Foci counts were normalized to the corresponding nuclear area, as described in Supplementary Information I: Biological material.

### Public Data

To compare *MetaboDynamics* and mixed ANOVA, we used a publicly available dataset [17]. In short, this dataset comprises six replicates of metabolite abundances (intracellular polar) in the cancer cell line HepG2 under four experimental conditions: control, metformin, glucose depletion, and a combination of metformin and glucose depletion. Metabolite abundances were quantified at five time points: 3 h, 6 h, 12 h, 24 h, and 48 h post-treatment.

### Data and Code availability

The primary dataset and the code used to analyze the data and generate the figures in this study are available at https://github.com/KatjaDanielzik/metabodynamics_paper, along with a *renv* [22] snapshot to ensure reproducibility.

## Methods

### MetaboDynamics

We have developed a hierarchical Bayesian model for the measured relative abundance *a*_*i*_ of replicate *i* of metabolite *m* at time point *t* under condition *c* (see Fig 1 A for example metabolite Orotidine). We chose this type of model because it allows us to quantify effects and their uncertainties in a principled way while applying partial pooling to mitigate overfitting. The R package *MetaboDynamics* offers several model variants for different scenarios that are relevant in practice (Supplementary Information II: Module 1). The package supports posterior predictive checks and visualizations of convergence criteria (see Supplementary Information I: Fig 5) to test model validity and various downstream analyses such as abundance trajectory clustering and functional enrichment. In the following, we describe one of the model variants to introduce the overall concept. In *MetaboDynamics*, this is the model *raw plus cell counts* with the option *sd per condition*. Other variants are detailed in Supplementary Information II: Module 1.

**Fig 1.**
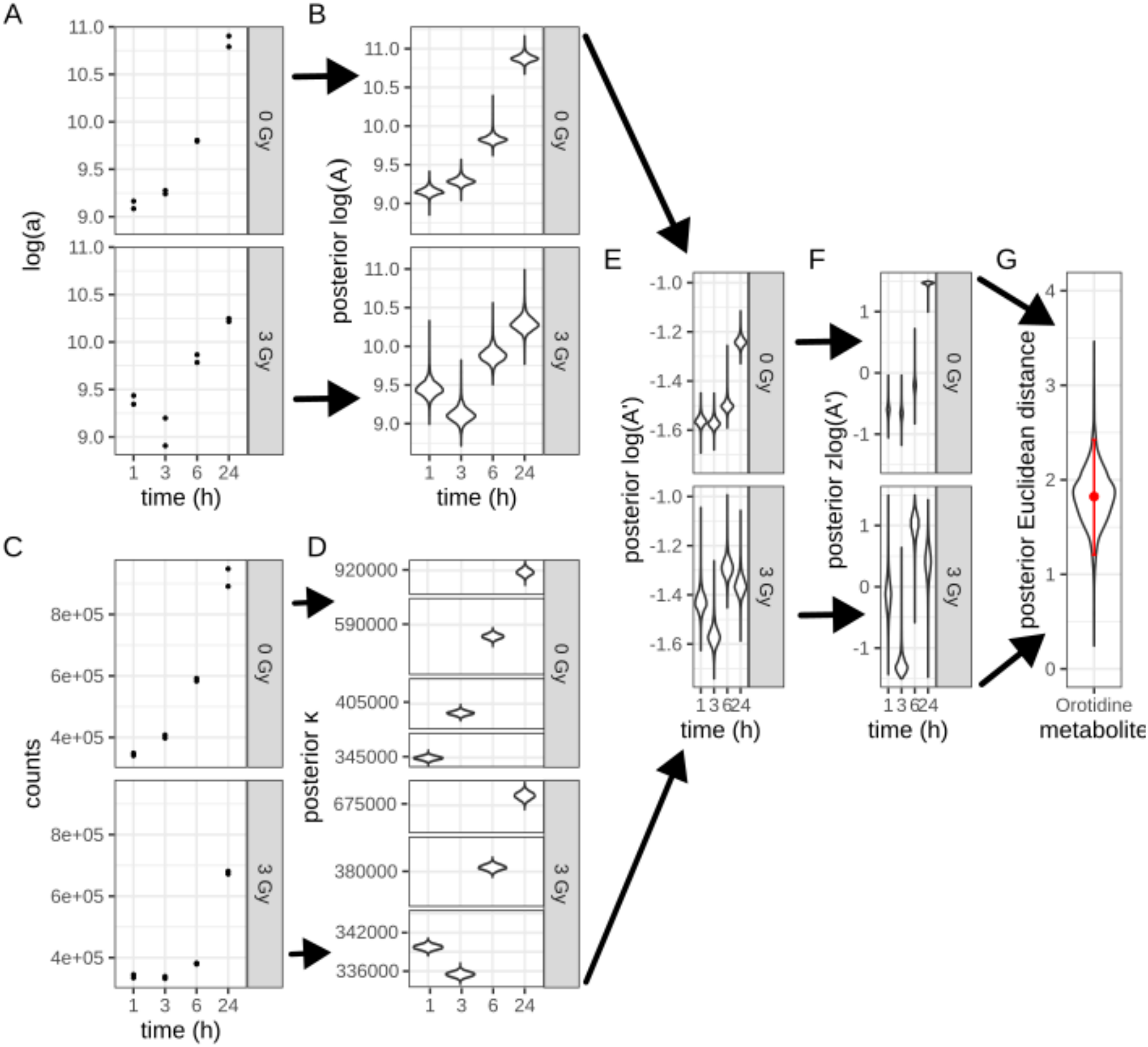
Modelling workflow of PMA in MetaboDynamics. The workflow is illustrated using one example metabolite: Orotidine in cancer cell line NCI-H460. The vertical axis refers to nomenclature used in the Methods section: (A) Log-transformed observed metabolite abundances (log(*a*))(vertical) per time point (horizontal) of Orotidine in cells irradiated with 0 Gy (top panel) and 3 Gy (bottom panel), one dot per replicate; (B) Log-transformed posterior distribution of *A* shown as violins at different time points (horizontal) and radiation doses (top vs. bottom panel); (C) NCI-H460 cell counts (*y*) (vertical) across time points (horizontal) for each replicate (dots) in 0 Gy (top panel) and 3 Gy(bottom panel); (D) Posterior distribution (violins) of the expected cell count *κ* (vertical) at different time points (horizontal) and radiation doses (top vs. bottom panel); (E) Posterior of metabolite abundance per cell (*A*^*′*^; vertical) on a log scale are shown as violins at different time points (horizontal), *A*^*′*^ is the result of dividing posteriors of *A* (panel B) by posteriors of *κ* (panel D); (F) Posterior distribution (violin) of z-scores of log *A*^*′*^; (G) Posterior distribution (violin) of Euclidean distance of Orotidine abundance dynamics between 0 Gy and 3 Gy in NCI-H460. In red the mean and 95% credible interval.

The example model combines two Bayesian models, one for metabolite abundances and one for cell counts. It thus allows propagation of uncertainty to the biologically most interesting level of metabolite abundance per cell. The next three subsections describe the two individual models and their combination.

#### Robust estimation of metabolite abundances

In the following example model, we assume that we have for the abundance of metabolite *m* per condition *c* and time point *t* only two replicates *i* = 1, 2, like in our primary dataset (unfortunately a common limitation). The model describes *a*_*i*_, the observed abundance of metabolite *m* at time point *t* and under condition *c* for observation *i* using a lognormal distribution:

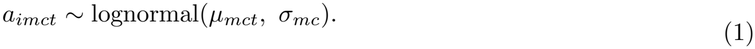

We chose the prior for *µ*_*mct*_ as weakly informative based on the observed range of metabolite abundances in our primary dataset (see Supplementary Information I: Fig 3 A):

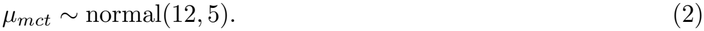

Metabolite abundances have a metabolite-specific degree of variability [20]. We further observed that metabolite-specific abundance variability differs between conditions and time points in both our primary and the public dataset (see Supplementary Information I: Fig 1 A). In contrast, we here estimate a metabolite *m* and condition *c* specific standard deviation parameter *σ*_*mc*_, effectively pooling information on the standard deviation across all time points within one combination of metabolite and condition. Finally, we assume that variability parameters across conditions share an underlying dependence structure. To model this, we treat *σ*_*mc*_ as random draws from an overarching distribution. This additional layer performs partial pooling across conditions for each metabolite, allowing information about the typical noise level to be shared:

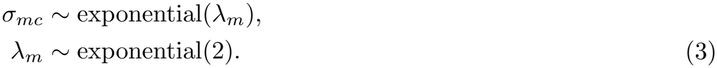

This pooling is necessary due to the small number of replicates, which would otherwise lead to unstable estimates. For datasets with a higher number of replicates, *MetaboDynamics* offers an alternative model option (*sd per time point*) with condition- and time-point-specific *σ* (Supplementary Information II: Module 1). Similarly to the prior for *µ*_*mct*_, we chose a weakly informative prior for *λ*_*m*_ based on the observed standard deviation of metabolite abundances in our primary dataset. A prior configuration like this seems to be suitable for the data (see Supplementary Information I: Fig 3 C and D). The validity of the complete model with its underlying assumptions and choice of priors will be tested by posterior predictive checks.

The expected mean metabolite abundance on the natural scale per condition and time point, denoted as *A*_*mct*_, is computed as the expected value of the lognormal distribution:

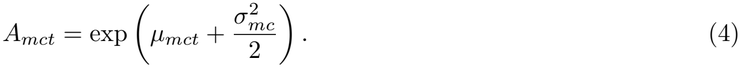

This calculation, along with the other analyses in this section, is implemented in the Stan [23] model. This approach allows joint modelling of abundances and counts and the use of drawn parameter estimates, resulting in distributions rather than point estimates of the quantities of interest (Fig 1 B).

#### Modelling of cell counts

Cell counts *y* (Fig 1 C) were modeled as Poisson distributed (Fig 1 D) with expected cell count *κ*_*ct*_ per condition *c* and time point *t*:

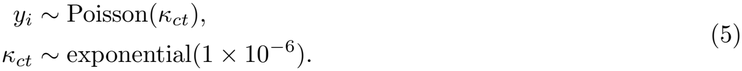

A weakly informative prior for *κ*_*ct*_ was chosen according to the observed order of magnitude of cell counts in our primary dataset (see Supplementary Information I: Fig 3 B).

#### Prior adaptability in MetaboDynamics

In *MetaboDynamics*, all priors can be adapted by the user in model versions that include joint modelling of metabolite abundances and cell counts (i.e., model *raw plus cell counts* see Bioconductor vignette “Guide to prior setting”), as these take as input metabolite abundances and cell counts on the natural scale and therefore are experiment-specific.

In cases where cell counts are not available, *MetaboDynamics* offers model options (model *scaled log* see Supplementary Information II: Module 1) that take as input normalized (e.g., by biomass), scaled (to a mean of zero and a standard deviation of one per metabolite *m* and condition *c*) log-transformed metabolite abundances. The model *scaled log* therefore operates on scaled metabolite abundances with fixed possible ranges. As a consequence, priors for model *scaled log* are fixed to weakly informative distributions and cannot be adapted by the user.

#### Change in metabolite dynamics

We defined the metabolite abundance per cell *A*^*′*^ (Fig 1 E):

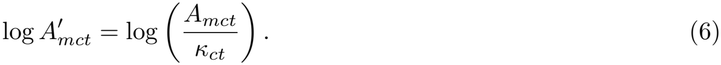

To allow for a direct comparison of the shapes of metabolite dynamics across different conditions or between metabolites, as used for downstream uncertainty-aware clustering (Supplementary Information II: Module 2), we standardize log(*A*^*′*^) by centering it to a mean of zero and scaling it to a standard deviation of one for each metabolite and experimental condition (Fig 1 F):

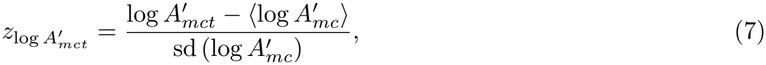

where 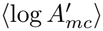 is the mean and 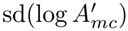 the standard deviation of log 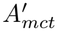 over time points *t*.

To quantify the plasticity of metabolite abundances for a single metabolite, we compute the Euclidean distance *d*_*mxy*_ for all pairs of experimental conditions *c*_*x*_ and *c*_*y*_ in the dataset between metabolite dynamics vectors (MDV) (i.e., vectors of 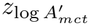 within one condition). With ***α***_*mx*_ the MDV for metabolite *m* in condition *x* and ***α***_*my*_ the MDV for metabolite *m* in condition *y*, the distance *d*_*mxy*_ is:

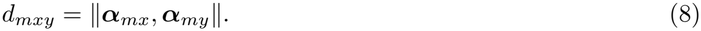

Euclidean distances near zero indicate similar metabolite abundance dynamics between conditions, and Euclidean distances far from zero indicate different metabolite abundance dynamics between conditions.

This approach gives each time point the same weight in the Euclidean distance calculation, which is particularly suitable for detecting qualitative shifts in the shape of dynamics, rather than estimating temporal derivatives or rates of change.

### Estimation of DSB repair efficiency

#### Modelling of *γ*H2AX foci per Area

Let *y*_*i*_ denote the observed number of *γ*H2AX foci per unit area for observation *i*, corresponding to cell line *l* and time point *t*. As *y*_*i*_ are strictly positive and can be right-skewed (Fig 2 A), we describe *y*_*i*_ using a Gamma distribution. The shape *α* and rate *β* of the Gamma distribution are expressed as functions of the mean *µ*_*lt*_ and coefficient of variation *ξ*_*lt*_. This reduces posterior correlations between *α* and *β* and enables prior specification in biologically interpretable quantities: *µ*_*lt*_ (expected number of foci) and *ξ*_*lt*_ (relative variability). Weakly informative priors were assigned independently to *µ*_*lt*_ and *ξ*_*lt*_ (see Supplementary Information I: Fig 4).

**Fig 2.**
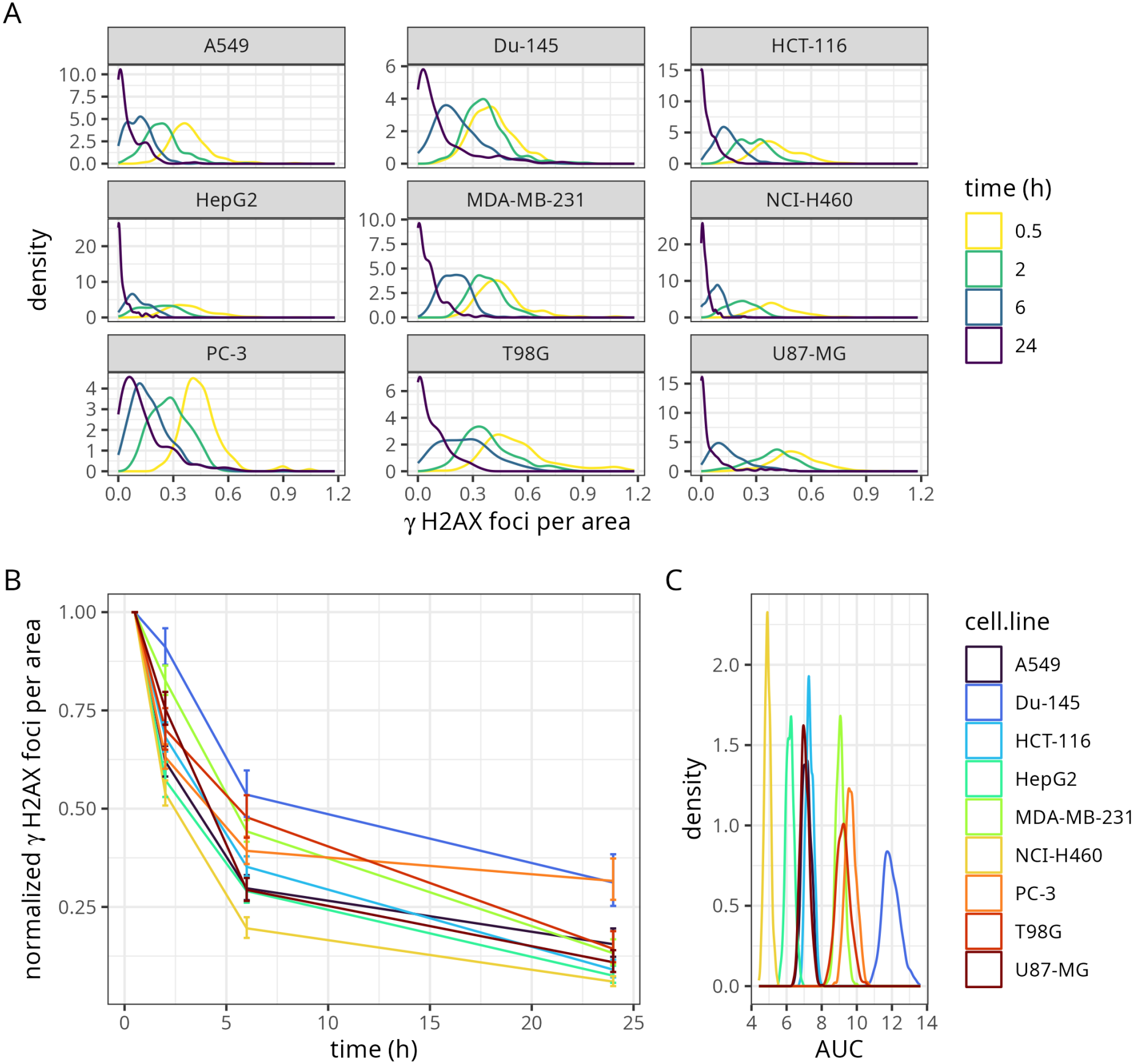
Bayesian modelling of DNA double-strand break (DSB) repair efficiency via *γ*H2AX foci dynamics. (A) Distribution of observed *γ*H2AX foci. One panel per cell line, one curve per time point; (B) Posterior estimates of *γ*H2AX foci per area divided by posterior estimates at 0.5 h. One line per cell line indicating the posterior mean; uncertainty bars are 95% credible intervals (CrI); (C) Posterior distribution of the AUC calculated from 1000 samples from (B), where a smaller AUC indicates faster DSB repair. One curve per cell line.

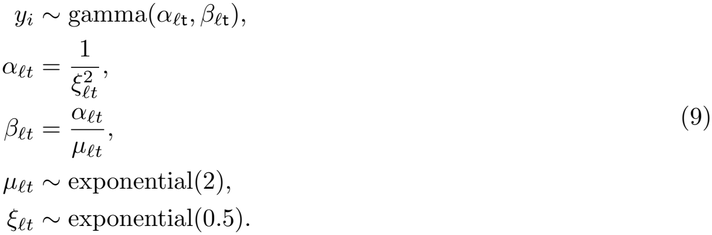

#### DSB repair efficiency

Temporal changes following irradiation were quantified as relative responses *R*_*lt*_ were ratios of expected foci density at time *t* to the reference measurement at 0.5 h post-irradiation for the same cell line:

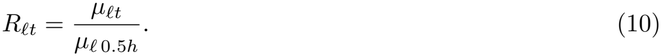

From the posterior distribution of *R*_*lt*_, 1,000 samples were drawn for each cell line and time point, generating 1,000 posterior trajectories of the relative response (Fig 2 B). For each cell line, the Area Under the Curve (AUC) was computed for each of these 1,000 posterior trajectories, resulting in a distribution of 1,000 AUC values per cell line (Fig 2 C). A smaller AUC indicates quicker decay of *γ*H2AX foci and is interpreted as a surrogate of quicker resolution of radiation-induced DNA double-strand breaks.

#### Correlation between changes in shape of metabolite dynamics and DSB repair efficiency

At this stage we have generated two sets of posteriors. For each of the nine cell lines *l* we have an (1) AUC_*l*_ posterior for the efficiency of DSB (previous subsection), (2) a posterior for the plasticity of each metabolite (MDVs *d*_*lm*_, Eq 8). If we sample from each posterior, we have nine pairs of values (AUC_*l*_, *d*_*lm*_) (Fig 4 B), which allows us to compute one value of the Spearman rank correlation between DSB repair and metabolite plasticity based on these nine pairs. If we draw many posterior samples, we can infer a whole probability distribution of that Spearman rank correlation.

To quantify the strength of evidence for a non-zero effect in a Bayesian framework, we use the *π* value [24], defined as

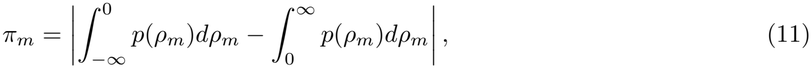

where *ρ*_*m*_ is the effect size (here: Spearman correlation coefficient *ρ*_*m*_ for metabolite *m*). In words, the value *π* ∈ [0, 1] is the absolute value of the difference of the two parts of the posterior left and right of effect size zero.

For instance, if the posterior lies wholly on one side of *ρ*_*m*_ = 0 (say, all sampled *ρ*_*m*_ > 0), one of the integrals in Eq 11 is 1, the other is zero, and therefore *π*_*m*_ = 1. That would be clear evidence for a correlation of DSB repair efficiency and plasticity of metabolite *m*. If on the other hand, half of the posterior lies left and half right of *ρ*_*m*_ = 0, then *π*_*m*_ = 0, thus no evidence for such a correlation.

Note that *π*_*m*_ ≈ 0 (no evidence for a correlation) is not equivalent to evidence for zero correlation. A posterior distribution leading to *π*_*m*_ ≈ 0 may be wide and thus in general can give finite probabilities to correlations *ρ*_*m*_≠ 0.

### Bayesian volcano plot

If the median of the parameter of interest (*ρ*_*m*_) is visualized on the horizontal and the *π*_*m*_-value on the vertical axis, the result is a Bayesian version of a volcano plot (see Fig 5). To our knowledge, [25] were the first to introduce a Bayesian version of the volcano plot, though with different axes. Our version has been implemented in R package *BayesVolcano* [26]. It takes posterior samples and computes x and y values and produces the plots as, e.g., shown in Fig 5.

### Implementation and validation of Bayesian models

All Bayesian models were written in Stan [27] and fitted with rstan [23]. Model convergence was assessed using the Gelman-Rubin convergence diagnostics 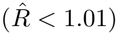, number of effective samples (>100), and sampling without divergent transitions or exceeding the maximum tree depth. Posterior predictive checks (PPCs) demonstrated that the models adequately captured the data (see Supplementary Information I: Fitting and validation of Bayesian models).

### Comparison of mixed ANOVA with MetaboDynamics on public HepG2 dataset

Since cell counts were unavailable for the public HepG2 data, we fitted the *MetaboDynamics* model *scaled log* to standardized log-transformed metabolite abundances (i.e. centering to a mean of zero and a standard deviation of one per metabolite and condition). As the dataset provides six replicates, and the coefficient of variation varies across time points (see Supplementary Information I: Fig 1 B) we fitted the *MetaboDynamics* model *scaled log* with the option *sd per time point*.

For comparison, mixed ANOVA analysis was performed using MetaboAnalyst [12]: the data were log-transformed, auto-scaled for every variable (mean = 0, standard deviation = 1), and analyzed as a *time series with one condition* in the *between-subjects* setting. Results were downloaded directly from the platform.

### MetaboDynamics availability and runtime

#### Software availability

*MetaboDynamics* [21] is an open-source R package available from Bioconductor https://bioconductor.org/packages/MetaboDynamics. Bug reports and questions can be addressed through GitHub https://github.com/KatjaDanielzik/MetaboDynamics.

#### Dependencies

*MetaboDynamics* is built on R 4.6.0 [28] with dependencies on *devtools* [29], *dplyr* [30], *tidyr* [31], *stringr* [32], *ggplot2* [33], *patchwork* [34], *dynamicTreeCut* [35], *ape* [36], *ggtree* [37], and *SummarizedExperiment* [38]. Over-representation analysis (ORA) of KEGG functional modules relies on KEGG IDs [39], and relevant module information can be retrieved via a built-in function using *KEGGREST* [40], but ORA can also be executed on user-provided annotation tables (Supplementary Information II: Module 3). The Bayesian models are written in *Stan* [23], pre-compiled with *rstantools* [41], and fitted using *rstan* [23]. The package accepts input as *data frames, tibbles* [42] or objects of class *SummarizedExperiment* [38]. *MetaboDynamics* reports convergence diagnostics and posterior predictive checks. Data are visualized as adaptable *ggplot* [33] objects. *MetaboDynamics* returns results as data frames or *SummarizedExperiment* objects depending on input for downstream analysis.

#### Runtime

Fitting the *MetaboDynamics* model to a dataset of 300 metabolites across two conditions with three replicates using the *raw plus cell counts* and *sd per condition* settings takes 5–10 minutes on four cores of a standard personal computer. The full workflow, including uncertainty-aware clustering and cross-condition cluster comparison, requires approximately 15 minutes. The primary computational bottleneck is the estimation of standard deviations *σ* with Stan. Runtime therefore increases with the number of metabolites, conditions, and setting *sd per time point*. Increasing the number of replicates often decreases the posterior uncertainty of the standard deviation and therefore can reduce sampling time. The setting *sd per condition* reduces the number of estimated standard deviations and therefore the runtime.

### Visualizations

Figures 1 to 4 in this manuscript were created in R using *ggplot2* (version 4.02) [33] and *patchwork* (version 1.3.2) [34]. Inkscape [43] was used to add arrows in figure 1. Fig 5 was created using *BayesVolcano* [26] (see BayesVolcano) and *patchwork*.

#### BayesVolcano

*BayesVolcano* [26] is an open-source R package freely available from CRAN https://cran.r-project.org/web/packages/BayesVolcano/index.html. Bug reports and questions can be addressed through GitHub https://github.com/KatjaDanielzik/BayesVolcano. The package is built on R 4.6 [28], using *devtools* [29], and depends on *HDInterval* [44] for posterior interval calculations, as well as *dplyr* [30], *tidyr* [31], *magrittr* [45], and *ggplot2* [33]. A wrapper function for extracting posterior samples from *rstan* [23] or *brms* [46] fit objects requires the respective package to be installed. *BayesVolcano* runs efficiently on standard personal computers with negligible runtime.

## Results

### MetaboDynamics Reveals Difference in Abundance Dynamics Beyond Differences in Mean Abundance

To evaluate the performance of *MetaboDynamics* in a setting where a competing method is technically available, we applied both *MetaboDynamics* and mixed ANOVA (see Methods) to a publicly available HepG2 dataset (see Public Data)). This dataset, unlike our primary dataset of nine irradiated cancer cell lines, satisfies the minimum requirement of three biological replicates per condition and time point of the mixed ANOVA implementation in MetaboAnalyst. Notably, mixed ANOVA is designed to test for differences in mean abundances between conditions, not for plasticity of metabolite abundances.

While MetaboAnalyst permits the use of independent samples per time point in its mixed ANOVA implementation, this does not align with the method’s fundamental assumption of repeated measures of the same individual [47]. Additionally, MetaboAnalyst’s example data consists of independent and pooled samples of multiple plants at each time point [48] and therefore does not fulfill the core assumption of mixed ANOVA. Nevertheless, we included this comparison to highlight that *shift in intercept*, as provided by commonly used methods, and *difference in shape* of trajectories quantified by *MetaboDynamics* are distinct.

Although the estimated mean abundance difference (from mixed ANOVA) and the posterior mean of Euclidean distances (indicating plasticity of metabolite abundances (PMA), from *MetaboDynamics*) show a general positive correlation (R = 0.35, p-value = 1.18e-05) (Fig 3 A), deviations between methods are present for a large subset of metabolites. This discrepancy becomes particularly evident when examining top-scoring metabolites of both methods.

**Fig 3.**
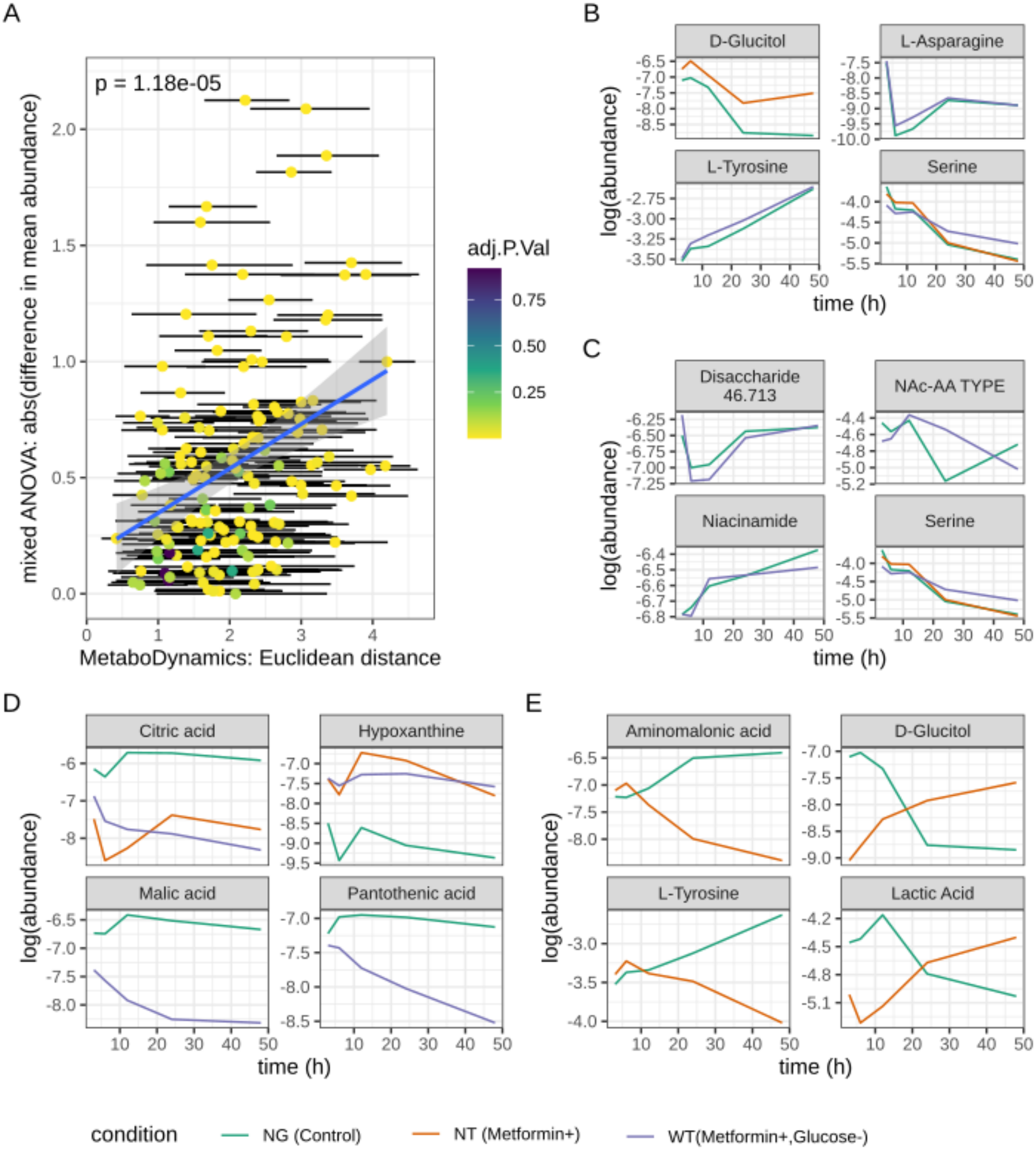
Comparison between results of mixed ANOVA and *MetaboDynamics*. For comparison the public HepG2 dataset was used (see Public Data). (A) Comparison between posterior mean of Euclidean distance (*MetaboDynamics*) between MDV of different conditions with 95% CrI (error bars) (horizontal) and estimated mean difference between MDVs (mixed ANOVA)(vertical) with corresponding FDR corrected p values (color scale), blue line and grey ribbon are fit of a linear regression with 95% confidence interval, respectively; (B) MDVs identified as highly similar (lowest posterior mean of Euclidean distance) between conditions by *MetaboDynamics*; (C) MDVs identified as highly similar (lowest difference in mean abundance and FDR corrected p-value > 0.05) by mixed ANOVA; (D) MDVs identified as highly dissimilar by mixed ANOVA (highest difference in mean abundance and FDR-corrected p-value *<* 0.05); (E) MDVs identified as highly dissimilar by *MetaboDynamics* (highest mean posterior Euclidean distance). (B-E) Panel titles name metabolites. Each line stands for a log abundance trajectory under one condition.

Since mixed ANOVA cannot formally detect similar abundance dynamics (i.e., it can only reject but not accept the null hypothesis of no difference in mean abundance), we filtered for metabolites with the lowest estimated difference in mean abundance between conditions and FDR-corrected p-values > 0.05.

Under this criterion, Serine was identified as having highly similar dynamics across all experimental conditions by both methods (Fig 3 B and C), and *MetaboDynamics* further identified L-Asparagine, L-Tyrosine, and Myo-Inositol with the lowest Euclidean distances between conditions (Fig 3 B). All three metabolites show a close relationship between their abundance dynamics across conditions. In contrast, NAc-AA-TYPE has a small difference in mean abundance according to mixed ANOVA (Fig 3 B), although the abundance dynamics deviate between NG (Control) and WG (Glucose-) at most time points. The mean abundance might be similar, but the dynamics is clearly not.

The abundance dynamics of Hypoxanthine under NG(Control) and NT(Metformin+) (Fig 3 D) display a nearly identical profile, differing only in intercepts. Mixed ANOVA identified them as significantly different (FDR-corrected p-value *<* 0.05). *MetaboDynamics*, on the other hand, detected D-Glucitol and Lactic Acid (Fig 3 E) as having different dynamics between Control and Metformin+ conditions. Although the mean abundance over time is similar, the minimum and maximum abundances occur at opposite ends of the time axis.

While there is undeniably some correlation between mixed ANOVA and *MetaboDynamics*, the patterns picked up by the two methods differ profoundly, with mixed ANOVA focusing on shifts of means, and MetaboDynamics quantifying differences in plasticity and dynamics.

### An Application of MetaboDynamics in Radiobiology

*MetaboDynamics* quantifies metabolic plasticity as a difference in shape of metabolite abundance dynamics in response to a challenge. In the following, we exploit this capability to (1) quantify plasticity of metabolite abundances (PMA) of cancer cell lines after treatment with ionizing radiation (IR), and 2) test the hypothesis that the speed at which radiation-induced DNA damage is resolved increases with PMA of nucleotide metabolism. The reasoning behing this hypothesis is that the demand of the repair of radiation-induced DSBs is reflected in metabolic adaptations, especially in nucleotide metabolism.

To test this hypothesis, we first quantified plasticity of metabolite abundances of nine cancer cell lines after exposure to IR of 3 Gy, in comparison to sham irradiation (0 Gy). With *MetaboDynamics*, we evaluated for each combination of cell line and metabolite the posterior distribution of Euclidean distances of metabolite dynamics vectors (i.e., 4D (4 time points) vectors of 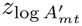 within one condition) between 0 Gy and 3 Gy.

We interpret the posterior means of these distances as measures of plasticity of the respective metabolite, and the 95% credible intervals (CrI) for the means as measures of uncertainty (Fig 1 G).

### Plasticity of metabolite abundance dynamics is specific to cell line and metabolic module

The degree of plasticity, i.e., the mean of Euclidean distances between MDVs of the same metabolite in different conditions, varies substantially across cell lines, not only in magnitude but also in pattern across metabolic modules (Fig 4 A). While DU-145 has relatively small median Euclidean distances across all modules, other cell lines display distinct profiles: MDA-MB-231 has a high degree of plasticity only in nucleotide metabolism; A549 displays high plasticity in all modules but amino acid metabolism; and HepG2 has a more uniform, moderate plasticity in all four metabolic modules.

**Fig 4.**
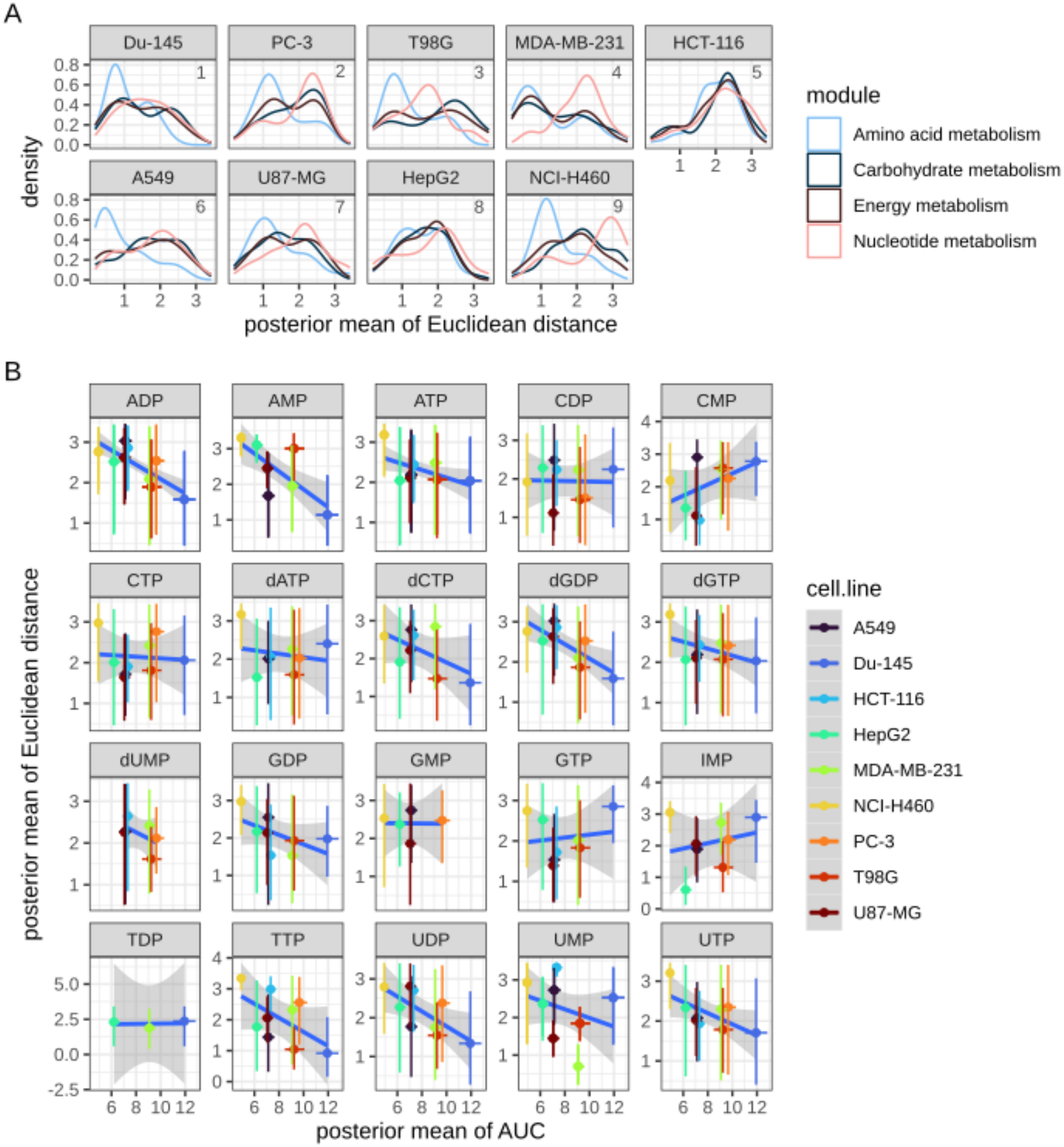
Posterior estimates of *MetaboDynamics* and Bayesian model of DSB repair efficiency on primary data set. (A) Distribution of mean Euclidean distances of metabolite dynamics vectors (MDVs) between 0 Gy and 3 Gy. One panel per cell line, one curve per metabolic module. Cell lines ordered according to DSB repair rate as measured by AUC (Fig 2C) from slowest to fastest; (B) Linear regression between AUC of DSB (horizontal) and metabolite-specific Euclidean distance of MDVs between 0 Gy and 3 Gy (vertical), with metabolites from nucleotide metabolism (panel titles). Uncertainty bars in both directions are 95% CrI. Blue line and grey ribbon are the linear regression fit and 95% confidence area, respectively.

### Efficiency of DSB repair is associated with plasticity of nucleotide metabolism

In the comparison of plasticity between cell lines, we observed a systematic trend: the mean Euclidean distance for metabolites associated with nucleotide metabolism increases from cell lines with slow DNA double-strand break (DSB) repair efficiency to those with fast repair (Fig 4 A).

This observation prompted us to investigate the relationship between plasticity and the DSB repair capacity at the single-metabolite level (see Fig 4 B). For many nucleotides and nucleosides, the building blocks of DNA, we could observe a negative correlation between the Euclidean distance (plasticity of the respective metabolite dynamics), and the mean AUC of DSB repair efficiency, i.e., more efficient DSB repair is correlated with higher plasticity of DNA-building blocks.

To quantify this relationship and its uncertainty, we used posterior samples from both the *MetaboDynamics* model and the Bayesian model of DSB repair efficiency and displayed the resulting distribution of correlation coefficients *ρ* as Bayesian volcano plots (see Methods). Among the investigated metabolic modules (Fig 5 A), nucleotide metabolism showed the most pronounced trend toward negative correlations between PMA and *γ*H2AX foci AUC, whereas such patterns were less apparent in the other modules.

**Fig 5.**
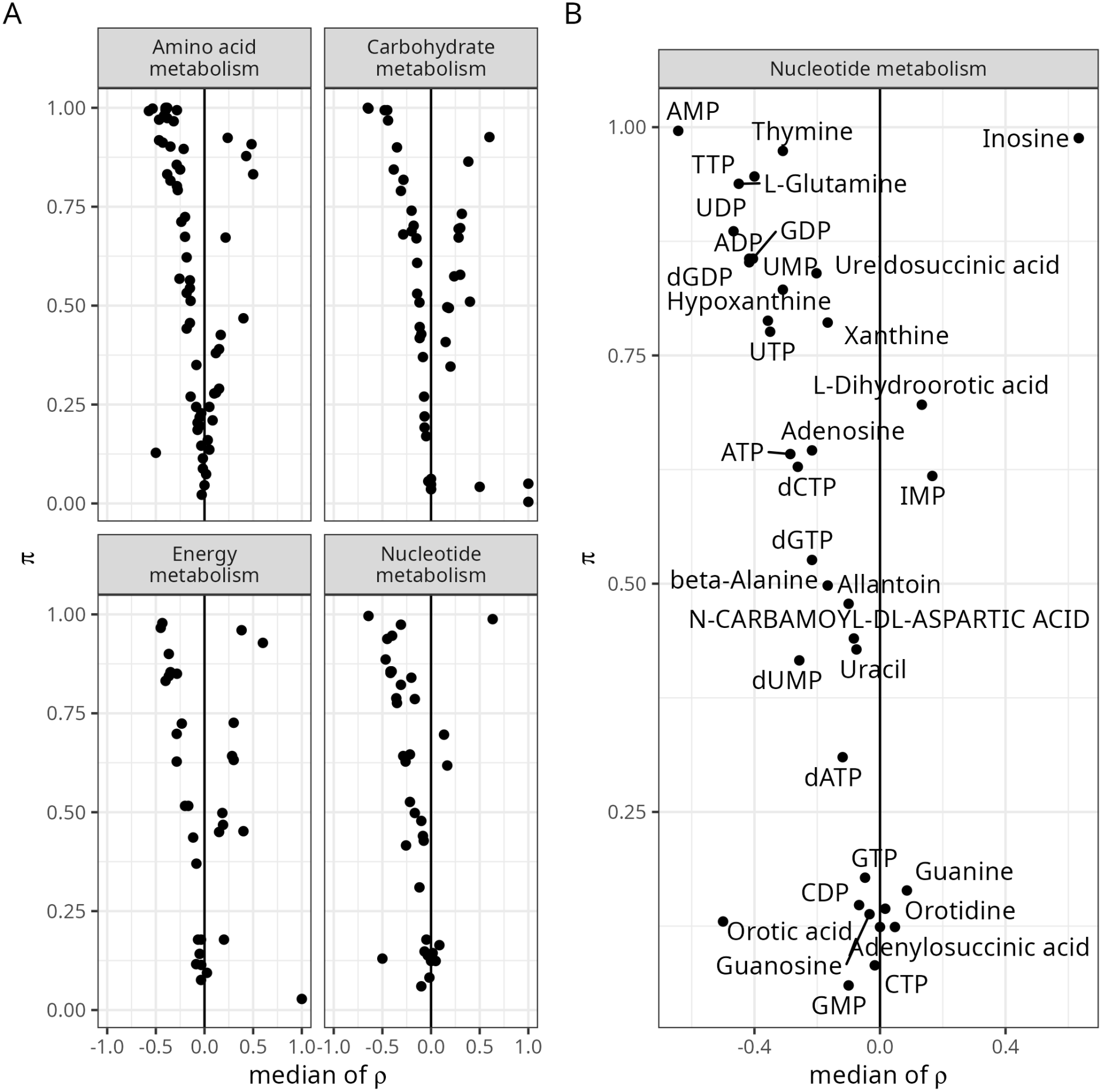
Bayesian volcano plots of correlation coefficients *ρ* (horizontal) between plasticity of metabolite abundances upon radiation and efficiency of DSB repair. One point per metabolite. Negative *ρ* indicate higher PMA in cell lines with lower *γ*H2AX foci AUC values, i.e., faster *γ*H2AX foci resolution. *π* (vertical) is the strength of evidence, with *π ≈* 1 indicating strong evidence. (A) Overview of four KEGG metabolic modules. One panel per module; (B) Nucleotide metabolism.

Within the nucleotide metabolism module (Fig 5 B), the only metabolite with strong evidence for a positive correlation between plasticity of metabolite abundances and *γ*H2AX foci AUC, i.e., small change in shape upon irradiation in cell lines with efficient repair, is Inosine (*ρ* = 0.64, 95% CrI = [0.23, 0.91], *π* = 0.99), a ribonucleosided (building block of RNA but not DNA). The other two metabolites with moderate evidence for weak positive correlations coefficients, L-Dihydrootic acid (*ρ* = 0.13, 95% CrI= [−0.11, 0.31], *π* = 0.69) and Inosine monophosphate (IMP) (*ρ* = 0.16, 95% CrI = [−0.28, 0.80], *π* = 0.62), are intermediates in Pyrimidine and Purine synthesis, respectively.

## Discussion

We introduce *plasticity of metabolite abundances* (PMA) as a quantitative metric to assess metabolic responses to experimental conditions. In our primary dataset of nine irradiated cancer cell lines, PMA in nucleotide metabolism consistently correlated with efficiency of DSB repair after irradiation. These findings are in agreement with our hypothesis that irradiation-associated changes in nucleotide metabolite abundance dynamics may be linked to the cellular DNA damage response, providing a basis for further mechanistic investigation.

The correlation between PMA of nucleotide metabolism and DSB repair efficiency is particularly interesting given the genetic heterogeneity of the studied cell lines, as they differ in tissue origin, cancer type, and oncogenic drivers. This suggests that this correlation could be a general feature. However, larger and more systematically characterized cell line panels will be required to determine how universal that correlation actually is, and to assess the influence of factors such as genetic background, proliferation, and cell cycle regulation.

Although nucleotide dependency is a pan-cancer property [49], a review by Kim et al. [50] emphasized that nucleotide dependency in diseases, including cancer, is tissue-specific. Tissues differ in their nutrient availability, and nucleotide supply can influence DNA repair capacity [9]. In our study, all cell lines were cultured in the same medium, which provides sufficient nucleosides and nucleotide bases for direct uptake and salvage. Additionally, our medium is rich in Glucose and Glutamine, which are substrates for *de novo* nucleotide synthesis. Thus, we measured the *potential* PMA under ideal nutrient conditions, rather than in a setting that mimics *in vivo* conditions. Consequently, we cannot distinguish between the contributions of nucleotide salvage from the medium and *de novo* synthesis. Nucleotides are not only building blocks for DSB repair but also dynamic regulators of cell signaling. Fluctuations in nucleotide abundance can influence whether a cell prioritizes damage control or, e.g., biomass synthesis [49]. The observed association may therefore reflect differences in the regulation of nucleotide metabolism during the radiation response. However, whether these changes involve increased nucleotide synthesis, altered salvage activity, or redistribution of metabolic flux toward DSB repair remains to be determined.

The concept of *plasticity of metabolite abundances* (as implemented in *MetaboDynamics* and applied here) differs from the established concept of *metabolic plasticity*, which refers to a cell’s capacity to rewire fluxes through alternative pathways in response to stress [51]. PMA may reflect underlying flux changes, but there are profound differences between these two notions, e.g., a flux change alters abundance only if production and consumption rates are unbalanced, while symmetric flux changes leave abundance unchanged.

This raises the question: Why study *plasticity of metabolite abundances* (PMA) if the mechanistic insight lies in flux changes? Metabolic fluxes can be investigated using approaches such as stable isotope tracing and metabolic flux analysis, while constraint-based modelling provides a complementary framework for exploring feasible metabolic states and flux distributions. These approaches differ in their experimental requirements, underlying assumptions, and the level of mechanistic information they provide. Stable isotope tracing in large-scale networks, such as cancer cells, requires substantial experimental and analytical effort and is therefore often unfeasible. Additionally, stable isotope tracing and many constraint-based modelling approaches assume steady state [52], an assumption unlikely to hold during acute stress responses like irradiation. Even when steady state is not required, an objective function (e.g., maximum growth or production of a specific metabolite) is needed for constraint-based modelling to distinguish between equally plausible flux solutions, and for many biological questions (e.g., cancer metastasis and responses to irradiation), this objective is unknown. In contrast, untargeted metabolomics enables the simultaneous assessment of a broad range of metabolites across multiple conditions and time points, making it particularly suitable for exploratory studies of dynamic metabolic responses. PMA complements flux-based approaches by providing a quantitative, uncertainty-aware measure of differences in metabolite abundance trajectories without requiring direct flux measurements or assumptions about the underlying metabolic network. As demonstrated in our dataset of irradiated cancer cell lines, this approach can identify biologically relevant associations and generate hypotheses for subsequent mechanistic investigations.

In our dataset of nine irradiated cancer cell lines and the public HepG2 dataset, we observed fluctuations in metabolite abundances not only in treated cells, indicating unbalanced production and consumption rates and thus flux changes, but also in control conditions (see Supplementary Information I: Fig 2). Steady-state can therefore not be assumed for these *in vitro* datasets. The observed fluctuations likely arise from experimental perturbations such as handling, media changes, or the act of removing cells from the incubator. In both datasets, cells were not metabolically or cell cycle synchronized, which can influence intracellular metabolite concentrations and fluxes [53]. While this preserves physiological relevance by avoiding artificial metabolic states [54], the difference in abundance trajectories between control and treated cells reflects a mixture of these confounding factors and the treatment effect. Capturing differences across the entire trajectory is also consistent with *in silico* simulations showing that metabolite abundances inherently fluctuate in response to stimuli [55], suggesting that such variability is a fundamental feature of cellular metabolism upon stimulus and information gain on these perturbations should not be restricted to differences at single time points or shifts in intercept. For quantifying PMA, we deliberately used Euclidean distances between MDVs in favor of time-point-specific analyses such as mixed-effect models [56–58] to capture the difference in the whole trajectory. We avoided smoothing-based methods, such as splines, functional ANOVA, or generalized additive models, due to sparse time points and limited knowledge of exact shapes of the underlying trajectories. By quantifying the difference between control and experimental metabolite abundance trajectories with Euclidean distances, i.e., PMA, *MetaboDynamics* provides an uncertainty-aware measure of condition-dependent temporal responses, including in datasets where metabolite abundances vary over time under control conditions.

In cases where normalization to cell counts is not feasible, *MetaboDynamics* expects scaling of metabolite abundances per metabolite, which consequently leads to loss of information on the difference in mean metabolite abundance between conditions. But this scaling is necessary to evaluate the *plasticity of metabolite abundances* as the same trajectory at different intercepts would lead to a non-zero Euclidean distance, contrary to the purpose of our approach. If the goal is to assess differences in mean abundance between conditions, numerous well-established tools exist for this purpose. Although *MetaboDynamics* was designed for studies without repeated measures, it can also serve as a valuable tool for data exploration in settings where more sophisticated models fail to converge, particularly in low signal-to-noise scenarios. In such cases, scaling metabolite abundances to a mean of zero and standard deviation of one per sample, metabolite, and condition helps to remove sample-specific intercepts prior to model fitting.

Two limitations have to be acknowledged for our primary dataset. First, in our primary dataset, only two biological replicates were available per condition and time point, resulting in wide credible intervals for the Euclidean distances. While this reduces the precision of PMA estimates, this is also a critical feature of the Bayesian model: the uncertainty in PMA directly reflects the uncertainty in metabolite abundance measurements. This propagation of uncertainty in combination with a Bayesian model of DSB repair efficiency through the entire analysis pipeline ensures that we are not overly confident in the resulting correlation coefficients. Our approach of integrating two Bayesian models of different omics layers can hereby reflect the variability of both omics layers in contrast to approaches that only employ a Bayesian model for metabolite abundances [13]. Second, although time points post-irradiation are not equally spaced, *MetaboDynamics* treats them as categorical by applying Euclidean distances between MDVs. The time points in this dataset were carefully chosen to represent early and late responses to radiation-induced DNA damage, and the categorical treatment ensures that they are evenly weighted despite differing distances between time points. For the application of *MetaboDynamics* to other datasets, we recommend equally spaced time points or similarly time points chosen to represent the knowledge about important time points. An additional limitation concerns the interpretation of *γ*H2AX foci dynamics as a surrogate of DNA double-strand break repair. Although the resolution of *γ*H2AX foci is commonly associated with the progression of the DNA damage response, it does not directly measure DSB repair efficiency and may also be influenced by DNA damage signaling, chromatin-associated processes, and cell cycle distribution [59, 60]. Consequently, the observed associations between PMA and *γ*H2AX foci AUC should be interpreted as exploratory relationships between metabolite abundance dynamics and the resolution of radiation-induced DNA damage signaling.

To our knowledge, this is the first study to quantitatively analyze, across multiple cancer cell lines, longitudinal plasticity in response to a treatment, thus offering a new way of analyzing longitudinal metabolite abundance data. By integrating PMA from *MetaboDynamics* with other modes of data (like DSB repair dynamics), *MetaboDynamics* enables uncertainty-aware multi-modal analysis. This approach is widely applicable to research questions in (cancer) metabolomics, particularly for hypothesis generation in high-throughput settings. Future studies could integrate single-cell metabolomics [61], flux analysis, transcriptomics, gene knockdowns, or genome-scale metabolic modelling to infer mechanistic links between PMA and redirection of flux. In this way, *plasticity of metabolite abundances* may serve as a bridge between untargeted metabolomics and mechanistic insight.

## Supporting information

Supplementary Information I on MetaboDynamics: Details of Biological Experiments and Computational Analyses

Supplementary Information II on MetaboDynamics: Software Modules

## Supporting information

**Supplementary Information I on MetaboDynamics: Details of Biological Experiments and Computational Analyses**

**Supplementary Information I: Biological material**

**Supplementary Information I: Fig 5**

**Supplementary Information I: Fig 1**

**Supplementary Information I: Fig 3**

**Supplementary Information I: Fig 4**

**Supplementary Information I: Fitting and validation of Bayesian models**

**Supplementary Information I: Fig 2**

**Supplementary Information II on MetaboDynamics: Software Modules**

**Supplementary Information II: Module 1**

**Supplementary Information II: Module 2**

**Supplementary Information II: Module 3**

## Author contribution

Conceptualization: KD, DH, JM, VJ

Data curation: KD, JM

Formal analysis: KD

Funding acquisition: JM, DH, VJ

Investigation: KD, DM, JM, KX

Methodology: KD, DH, SK, JM

Project administration: JM, DH

Resources: JM, TS

Software: KD, SK

Supervision: DH, JM

Validation: KD

Visualization: KD, DH

Writing – original draft: KD, DH

Writing – review and editing: JM, SK, VJ, KD, DH

KD, DH, JM, and VJ contributed to the conceptualization of the study. KD, SK, and DH developed the methodological framework of *MetaboDynamics*, (with J.M. contributing to its biological application and experimental design). KD, SK, and DH contributed to the development of *BayesVolcano*. KD developed the Bayesian model for *γ*H2AX foci dynamics and performed the statistical analyses and data visualization. JM designed and supervised the experimental radiobiological studies and coordinated the generation of the experimental dataset. KX performed sample preparation, and DM conducted the LC-MS measurements in the laboratory of TS. DH supervised the computational methodology, while JM supervised the experimental research and its biological interpretation. KD prepared the original manuscript draft, with contributions from DH. All authors reviewed and approved the final manuscript.

