## Supplementary Information I on MetaboDynamics: Details of Biological Experiments and Computational Analyses for "MetaboDynamics: A Bayesian Approach to Quantifying the Plasticity of Longitudinal Metabolite Abundances"

#### 1 Biological Material

For convenience, we repeat the experimental procedures for cell line culturing, and $\gamma$H2AX foci quantification as described in Krystofiak et al. [1].

##### 1.1 Culturing of cell lines

Cell lines were purchased from the American Type Culture Collection (ATCC, Manassas, VA, USA). All cell lines were cultured in Dulbecco's modified Eagle's medium (DMEM, Life Technologies, Carlsbad, CA, USA) supplemented with 10 % fetal bovine serum (FBS) with addition of 1 % penicillin-streptomycin (Pen-Strep, Life Technologies) and maintained in a humidified incubator at 37°C and atmosphere containing 5 percent CO2. All cell lines were authenticated through STR sequencing and analysis performed with the GenePrint 10 System (Promega Corp., Madison, WI, USA) in accordance with the ANSI/ATCC ASN-0002-2011 standardization of STR profiling guidelines. All cell lines were routinely tested for mycoplasma contamination.

##### 1.2 Quantification of $\gamma$H2AX foci

The ImageJ macro Focinator version 2.2 and the R-based batch mode were applied to automatically count yH2AX foci as previously described [2,3]. The Focinator counts foci for each pre-selected region of interest defined as nuclei by Hoechest33342 staining automatically. Foci are detected as a command of Image ‘Find maxima’ and discriminated from the surrounding pixels out of 16-bit grey scale image by signal peaks coming from fluorescence intensities. The same values of background correction and cut-off were applied to all analyzed pictures within all experiments. Obtained foci counts were normalized to the respective area (Pixel2) of the ROI. The software, instructions and supporting information are obtainable at http://www.focinator.oeck.de.

##### 1.3 Quantification of metabolite abundances

Cells were exposed to 3Gy of x-ray ionizing radiation using photon beams produced with a X-RAD 320 X-Ray Biological Irradiator with a MIR-324 X-ray tube, with 1.65mm beam conditioning filter (Precision X-Ray, North Branford, CT, USA). Irradiations, with an initial energy of 320 keV and a rate of 3.75Gy/min at a distance of 50cm from the x-ray tube window were controlled by a parallel dosimetry with a PTW 7862 parallel plate transmission chamber and PTW UNIDOS dosimeter (Precision X-Ray). To extract samples, 5:3 methanol:acetonitrile solution was used for medium samples and 5:3:2 methanol:acetonitrile:water solution – for cell samples (all components of the extraction solutions had LC-MS grade). The extraction solutions were pre-chilled to -20 °C. Before extracting metabolites from the attached cells, the medium was completely aspirated, and cells were washed once with an equal volume of PBS pH 7.4. For a 6-cm cell culture dish, 500 µl of the extraction solution was added. Cells were detached from the dish surface with a plastic cell lifter. The content of the dish, including the cell pellet, was transferred to 1.7 ml microcentrifuge tubes. The tubes were briefly vortexed and then frozen at -80 °C for at least 1 hour. After thawing, the tubes were vortexed again. Tubes were centrifuged at 20,800 g for 20 min at 4 °C to remove the pellet and stored until the analysis. Before transferring into vials for LC-MS analysis, sample centrifugation was repeated with the same parameters. Metabolites were separated on the SeQuant ZIC-pHILIC column (2.1 $\times$ 150 mm, 5 $\mu$m beads, Merck KGaA) installed in UHPLC system Ultimate 3000 Dionex LC system (Thermo). Injection volume was 5 µl. Flow rate was as follows: 0.2 ml·min-1 0–21 min, 0.3 ml·min-1 21–22.1 min, 0.2 ml·min-1 22.1–22.5 min. Solvent A was 20 mM ammonium carbonate with 0.01 % (v/v) ammonium hydroxide.

Solvent B was 100 acetonitrile. The mobile phase composition (by percentage of the solvent B) was: linear gradient from 80 % to 30 % 0–12.5 min, 30 % 12.5–15 min, linear gradient from 30 % to 80 % 15–15.1 min, and maintaining 80 % until 22.5 min. Column compartment temperature was maintained at 30 °C, while the autosampler tray was maintained at 4 °C. Chromatographic eluent was ionized in HESI-II electrospray ion source and analyzed by Thermo Q Exactive mass spectrometer. The ion source operated in polarity-switching mode. Gas parameters: sheath gas 25 AU, auxiliary gas 3 AU, sweep gas was turned off. Spray voltage was switching between -3.3 kV and +4.8 kV, capillary temperature set at 325 °C, S-lens RF level 65, auxiliary gas temperature 200 °C. Metabolites were analyzed in the range 72–1080 m/z. For metabolite identification, mass spectra were recorded with a high-resolution mass spectrometer providing mass accuracy of 3 ppm. Metabolites were identified based on accurate mass measurements (mass accuracy within 3 ppm) and retention time matching against authentic reference standards analyzed under identical chromatographic conditions. Data were reviewed and analyzed in MAVEN45, results were metabolite intensities as peak areas.

#### 1.4 KEGG database annotation

To obtain KEGG IDs the metabolite names were queried in the graphic user interface of MetaboAnalyst [4] and subsequently hand curated due to missing or mismatched metabolites. Annotations of metabolites to KEGG metabolic modules were obtained using the *get ORA dataframes* function in *MetaboDynamics*, which employs the KEGGREST package [5].

### 2 Metabolite abundance dynamics and variability

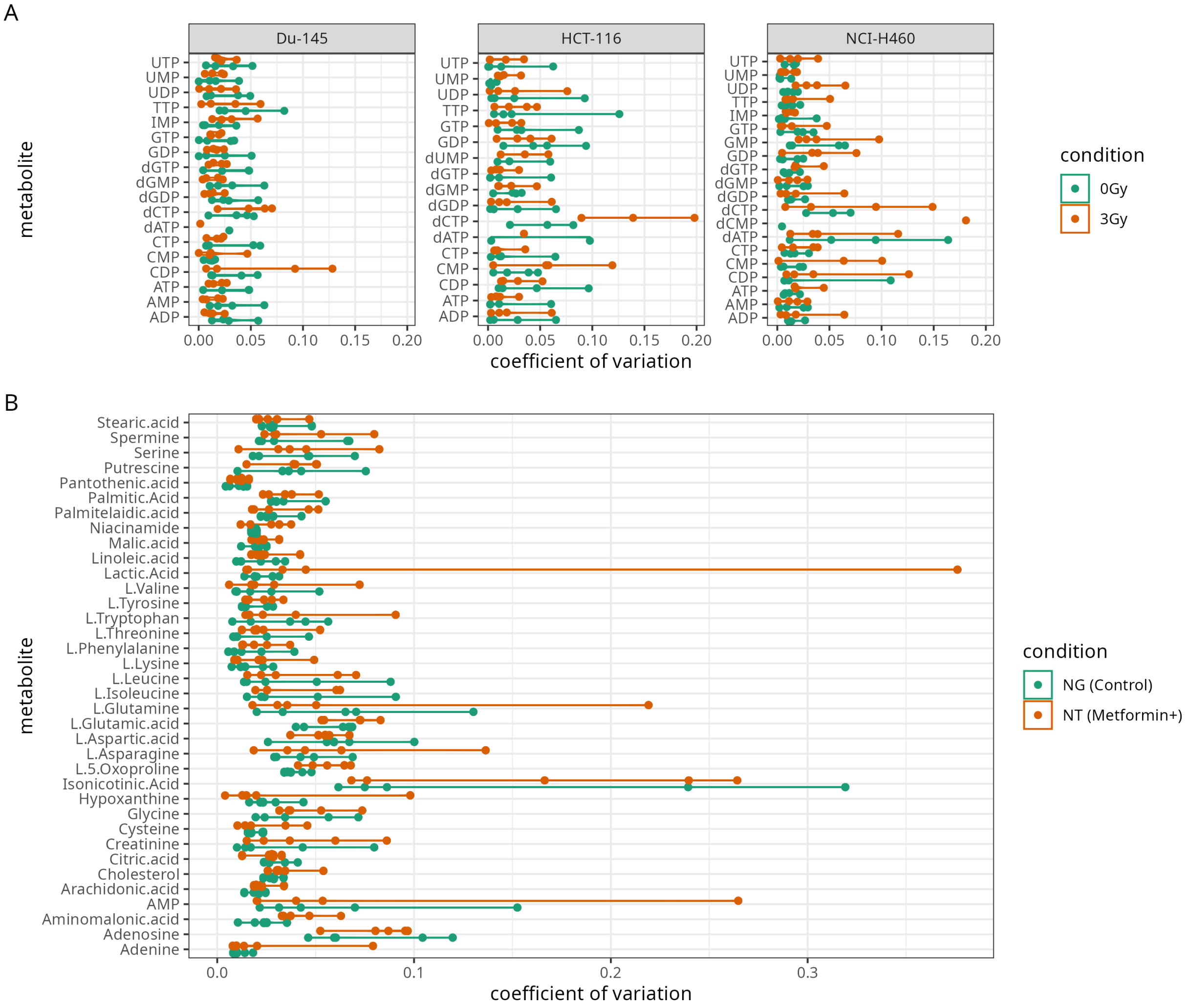



**Fig 1. Variation of metabolite abundances.** Coefficient of variation (cv = sd/mean) of log-transformed metabolite abundances in primary data set of nine (sham-) irradiated cancer cell lines (A) and public HepG2 data set (B), green and red distinguish the two conditions; (A) Panels: cell lines.

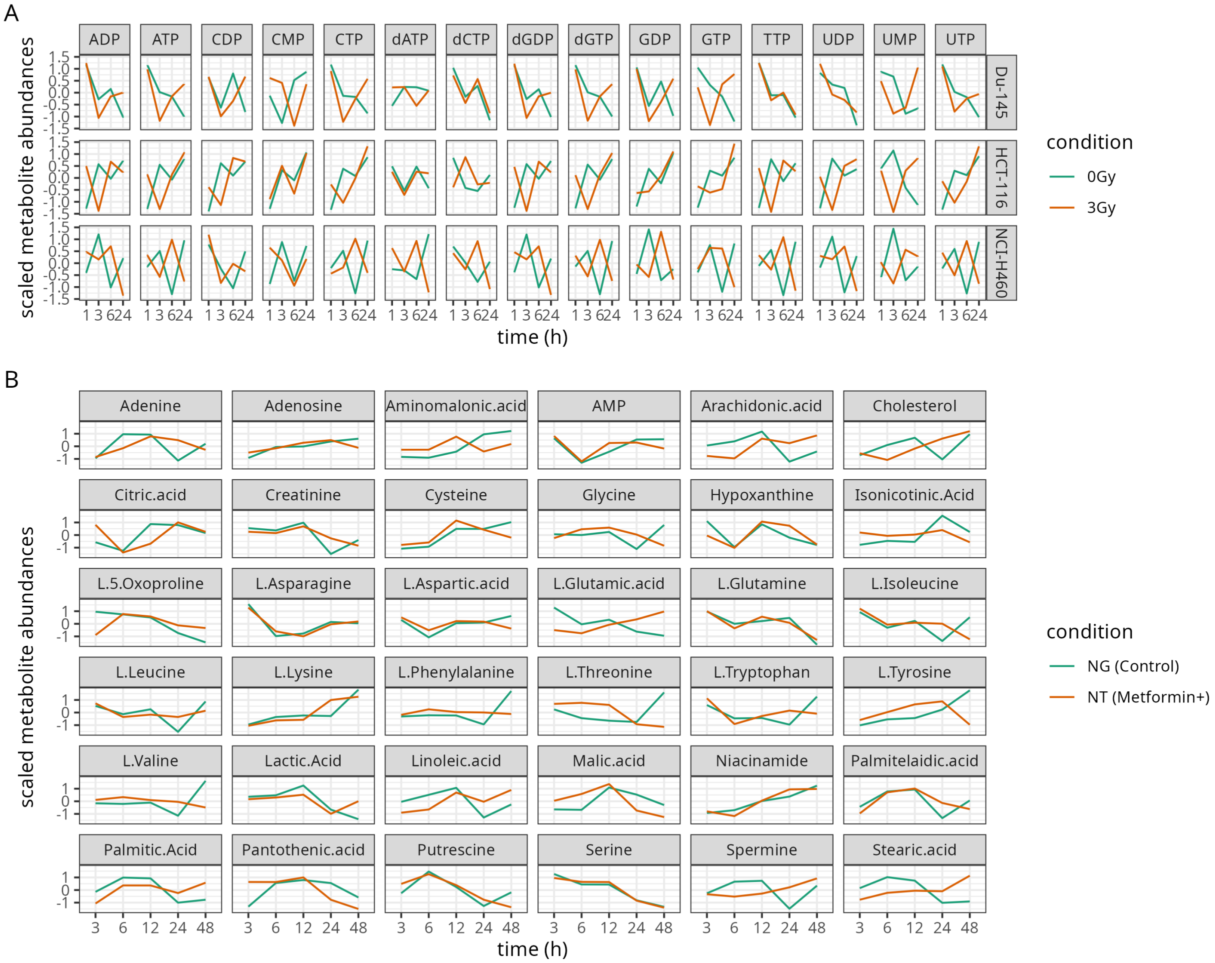



**Fig 2. Metabolite dynamics vectors (MDVs)** in: (A) primary data set of nine (sham-) irradiated cancer cell lines. Horizontal panels are metabolites, vertical panels three selected cell lines; (B) public HepG2 data set [6], panels are metabolites. Green and red distinguish the two experimental condition in (A) and (B).

### 3 Priors

#### 3.1 Fitting of MetaboDynamics to primary data set

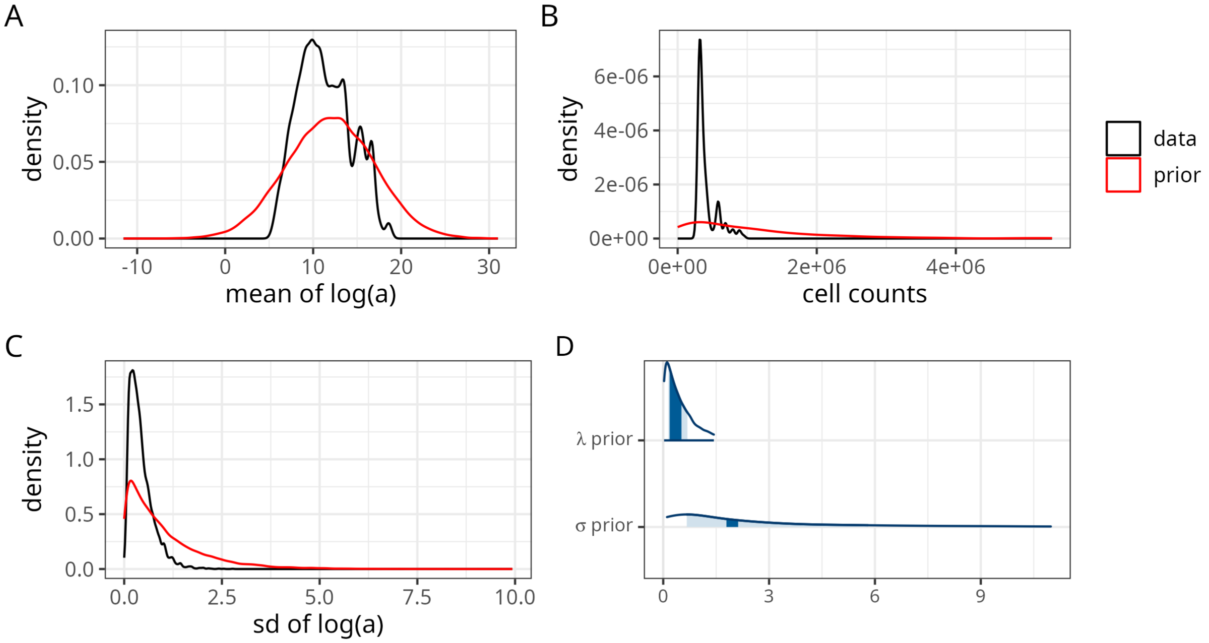


**Fig 3. Prior distributions chosen for fitting of *MetaboDynamics* to primary data set.** A-C: Density curves of experimental data (black curve) and chosen priors (red curve) for application of *MetaboDynamics* to primary dataset of nine irradiated cancer cell lines; (A) Metabolite, condition and time point specific mean of log-transformed abundances. Red line: prior for $\mu$; (B) cell counts on natural scale, red line: prior for $\kappa$; (C) Metabolite, condition and time point specific standard deviation of log-transformed abundances, red line represents exponential(exponential(2)) as the distribution $\sigma_{mc}$ are pooled to, with $\lambda_{mc} \sim \text{exponential}(2)$; (D) prior distributions for $\lambda \sim \text{exponential}(2)$ and $\sigma \sim \text{exponential}(\lambda)$, dark blue vertical line: median, light blue area: 50% CrI, dark blue curve: 90% CrI.

#### 3.2 Modelling of $\gamma$H2AX foci per Area

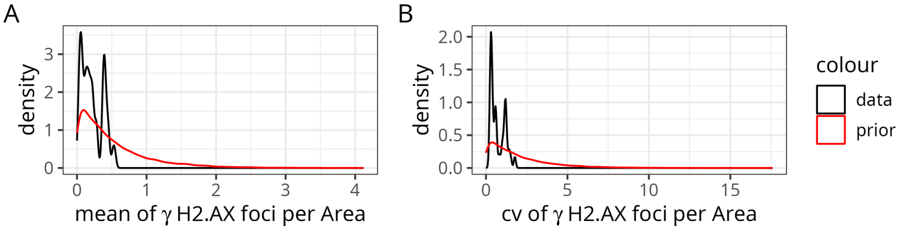


**Fig 4. Prior distributions of *$\gamma$H2AX foci per Area* model.** Density curves of experimental data (black curve) and chosen priors (red curve) for modelling of $\gamma$H2AX foci per area. (A) Cell line and time points specific mean of $\gamma$H2AX foci per Area. Red line: prior for $mu_{\ell t}$, (B) Cell line and time points specific coefficient of variation (cv) of $\gamma$H2AX foci per area, Red line: prior for $cv_{\ell t}$.

### 4 Fitting and validation of Bayesian models

#### 4.1 MetaboDynamics: Primary data set of nine irradiated cancer cell lines

The *MetaboDynamics* model was fit to all nine cell lines using four chains and 2000 iterations per chain. The target average acceptance probability was set to 0.99, and the maximum treedepth was set to 14. All subsequent figures were generated with *MetaboDynamics* [7] and *patchwork* [8].

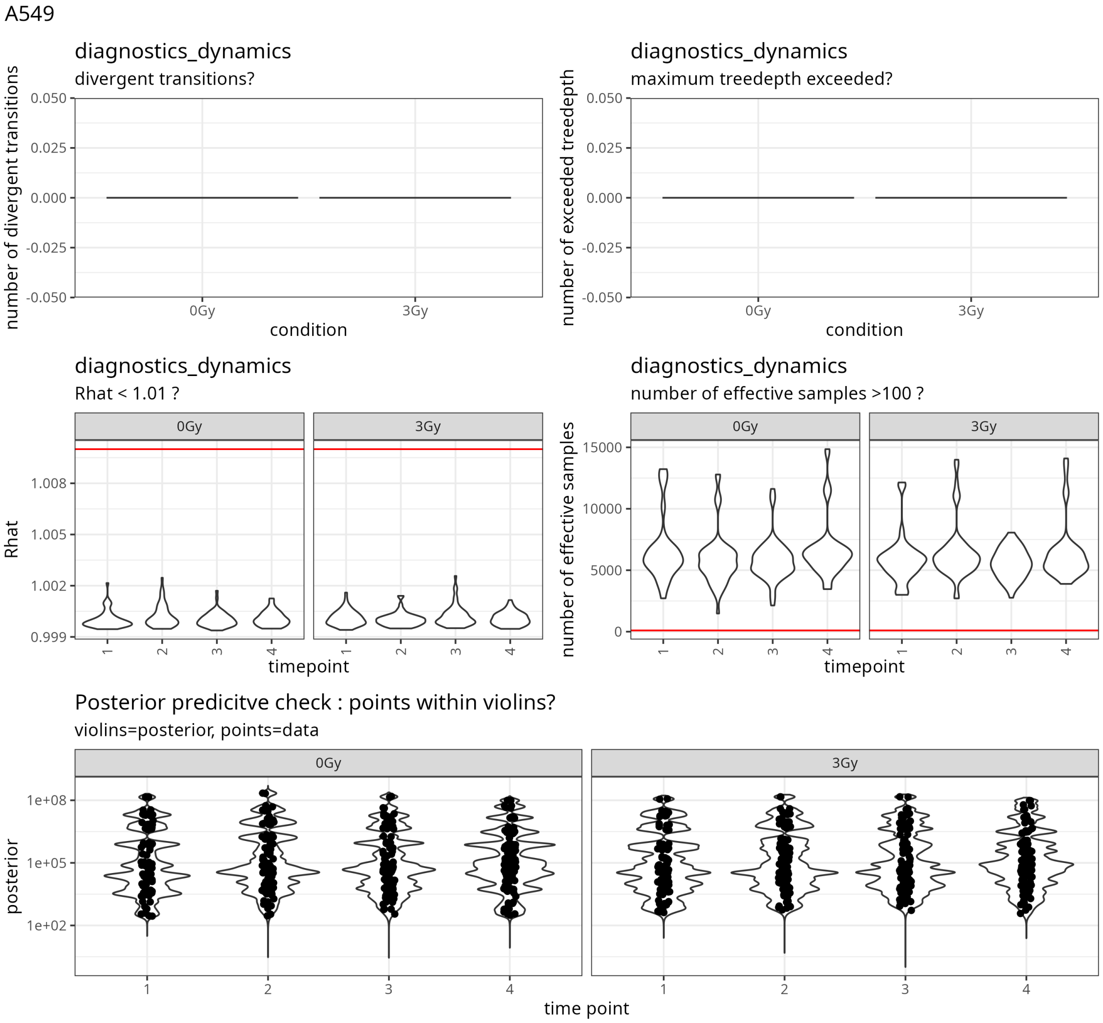


**Fig 5.** Diagnostic criteria and PPC for A549, visualizations are as implemented in *MetaboDynamics*.

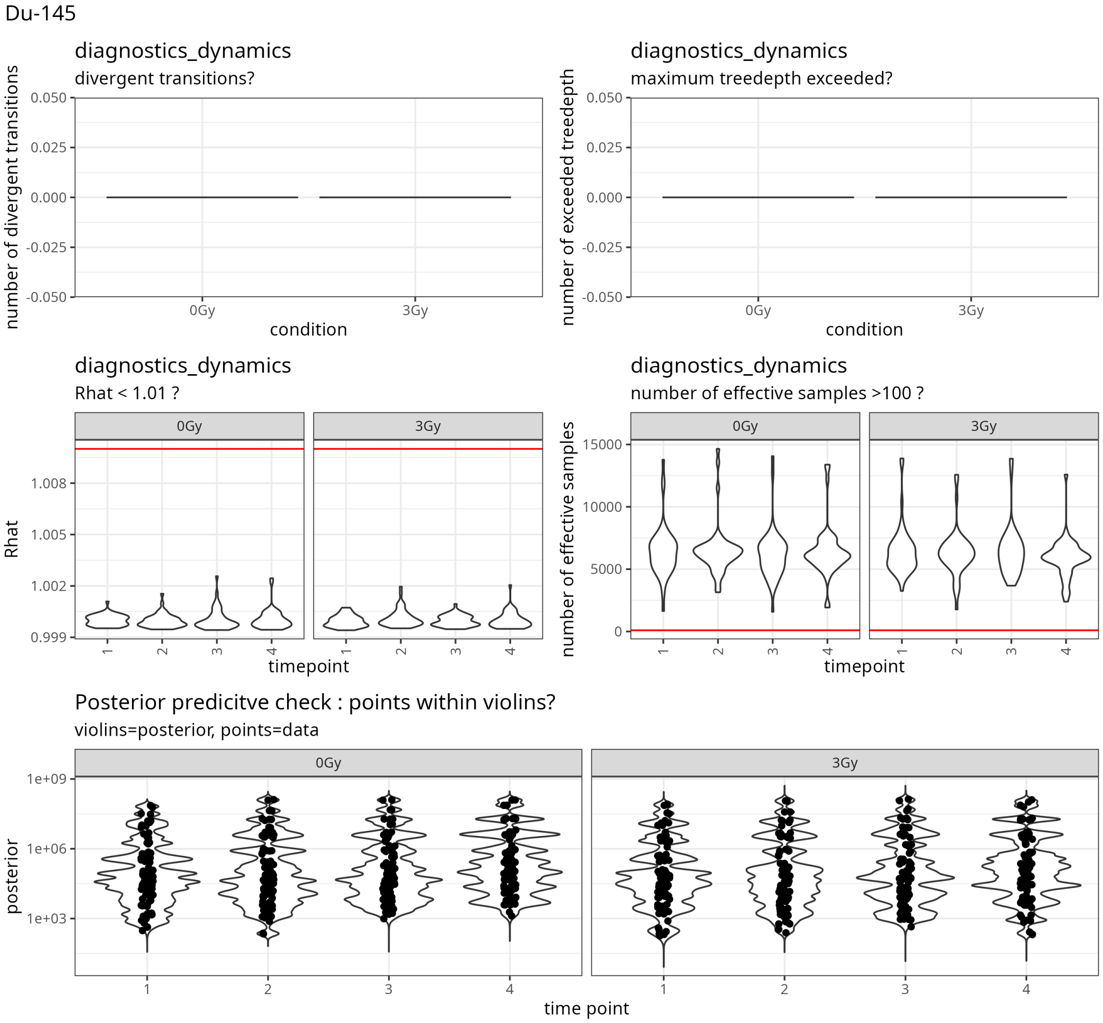


**Fig 6.** Diagnostic criteria and PPC for Du-145, visualizations are as implemented in *MetaboDynamics*.

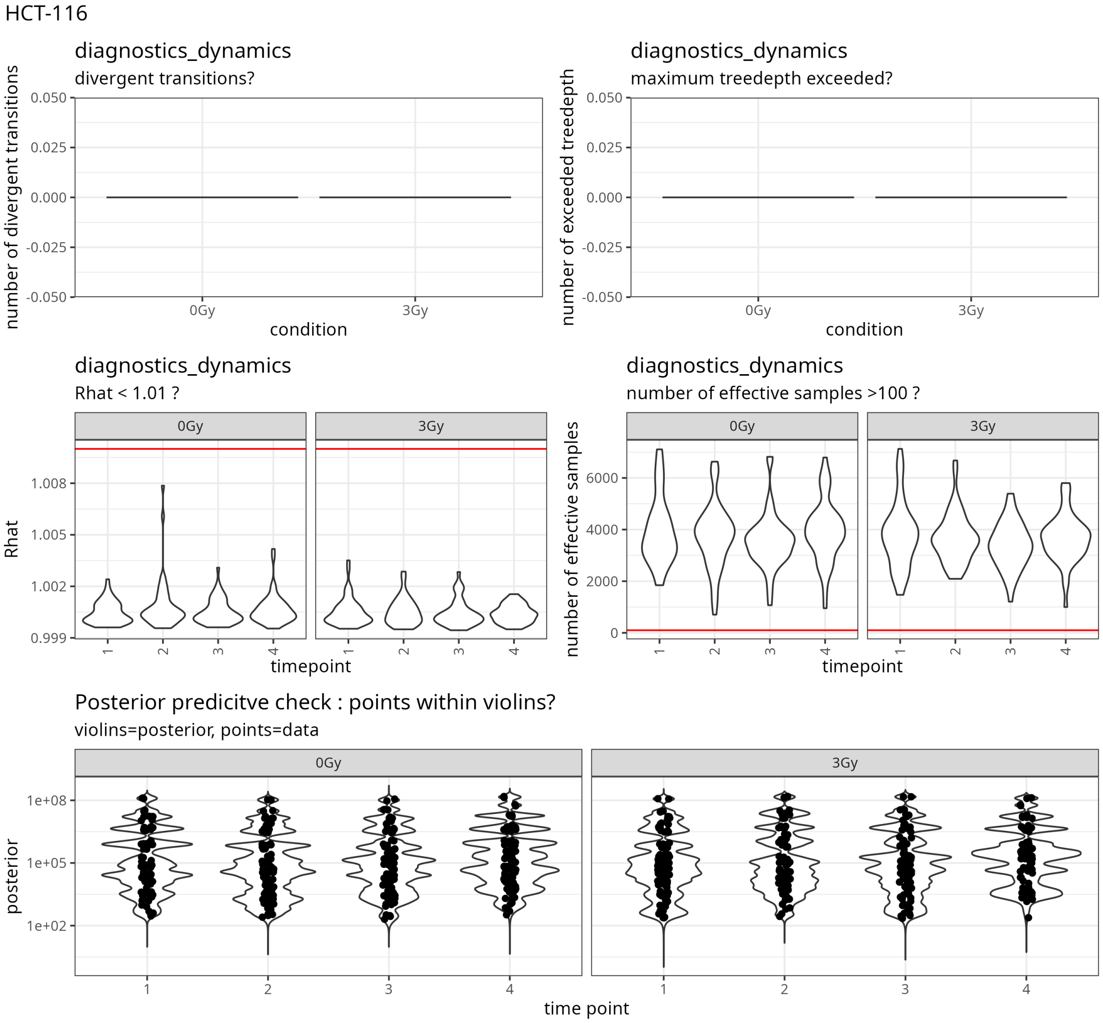


**Fig 7.** Diagnostic criteria and PPC for HCT-116, visualizations are as implemented in *MetaboDynamics*.

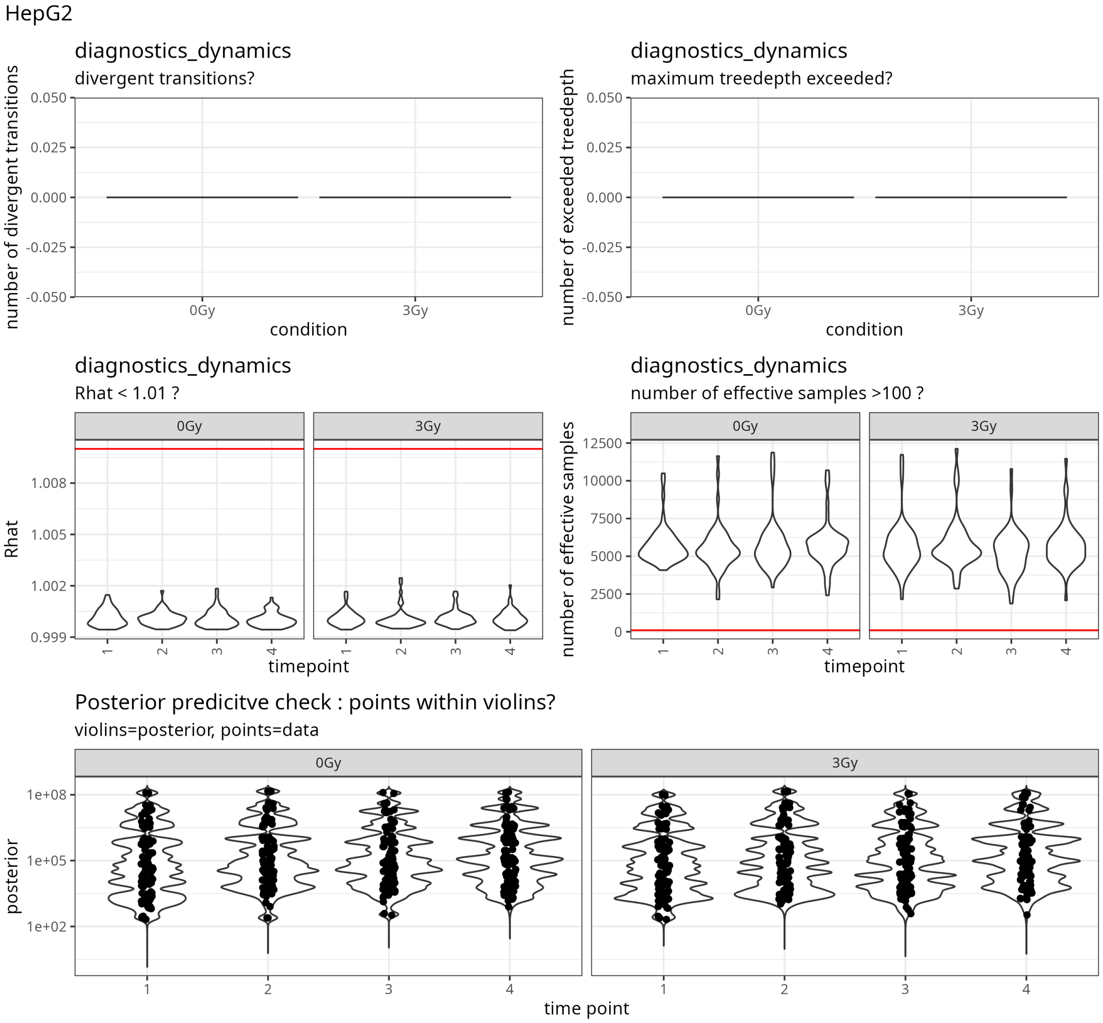


**Fig 8.** Diagnostic criteria and PPC for HepG2, visualizations are as implemented in *MetaboDynamics*.

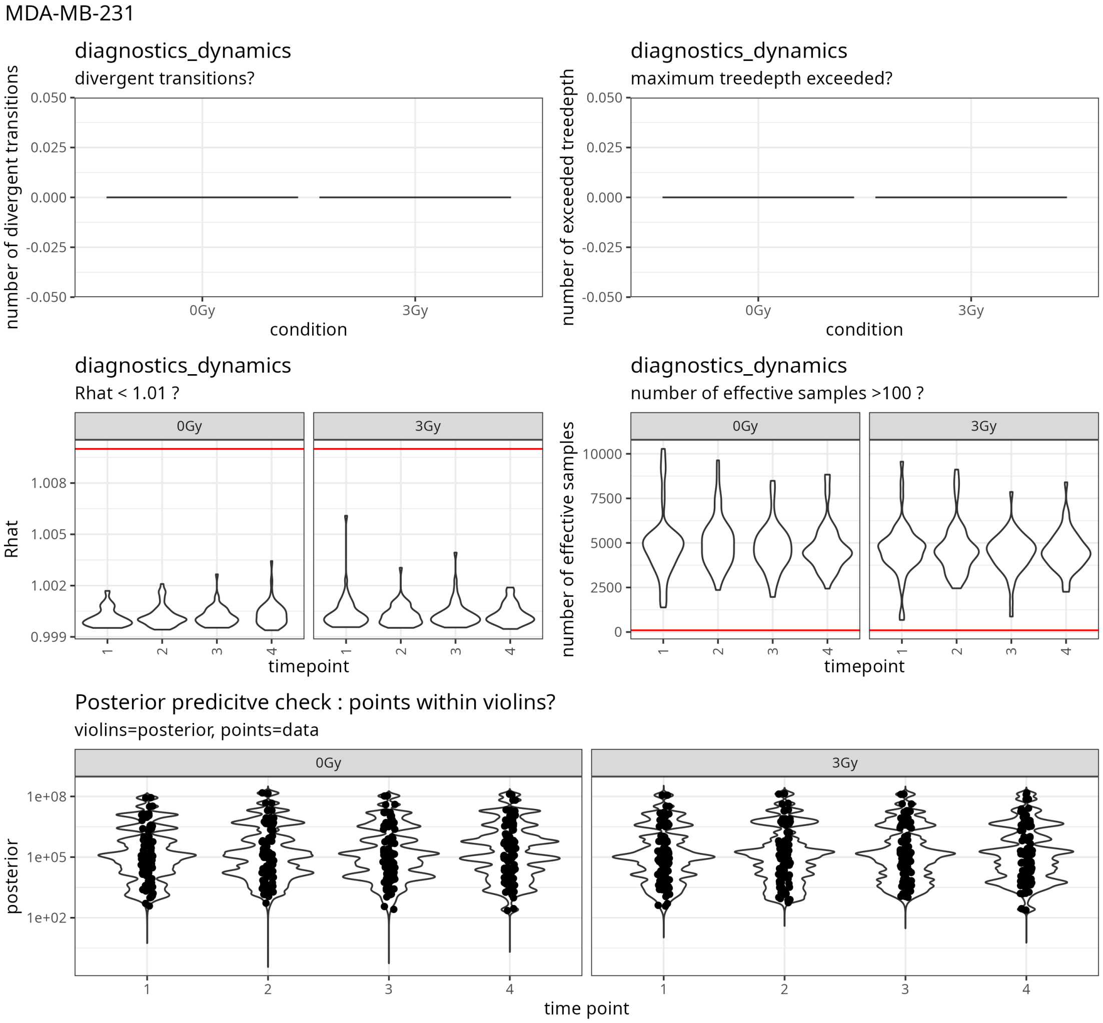



**Fig 9.** Diagnostic criteria and PPC for MDA-MB-231, visualizations are as implemented in *MetaboDynamics*.

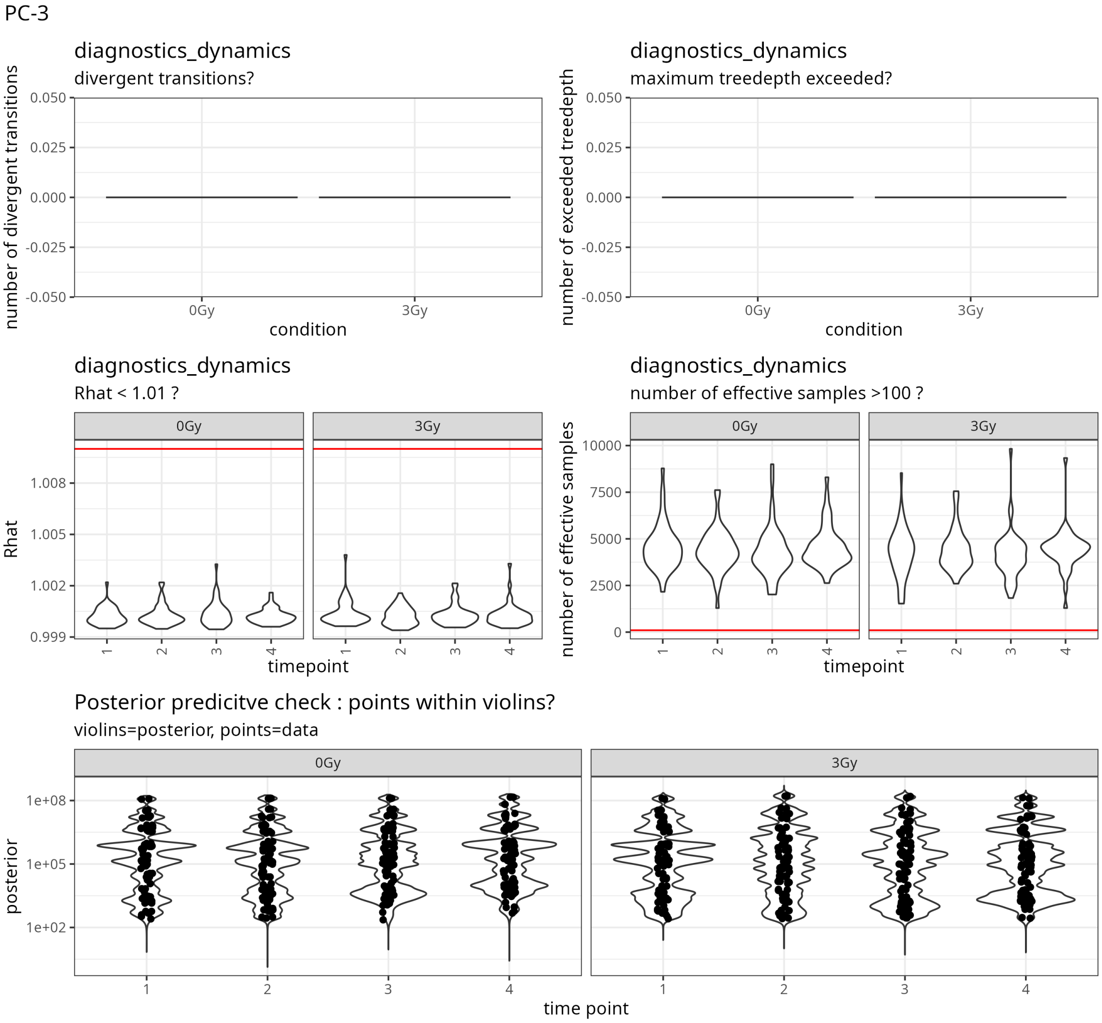


**Fig 10.** Diagnostic criteria and PPC for PC-3, visualizations are as implemented in *MetaboDynamics*.

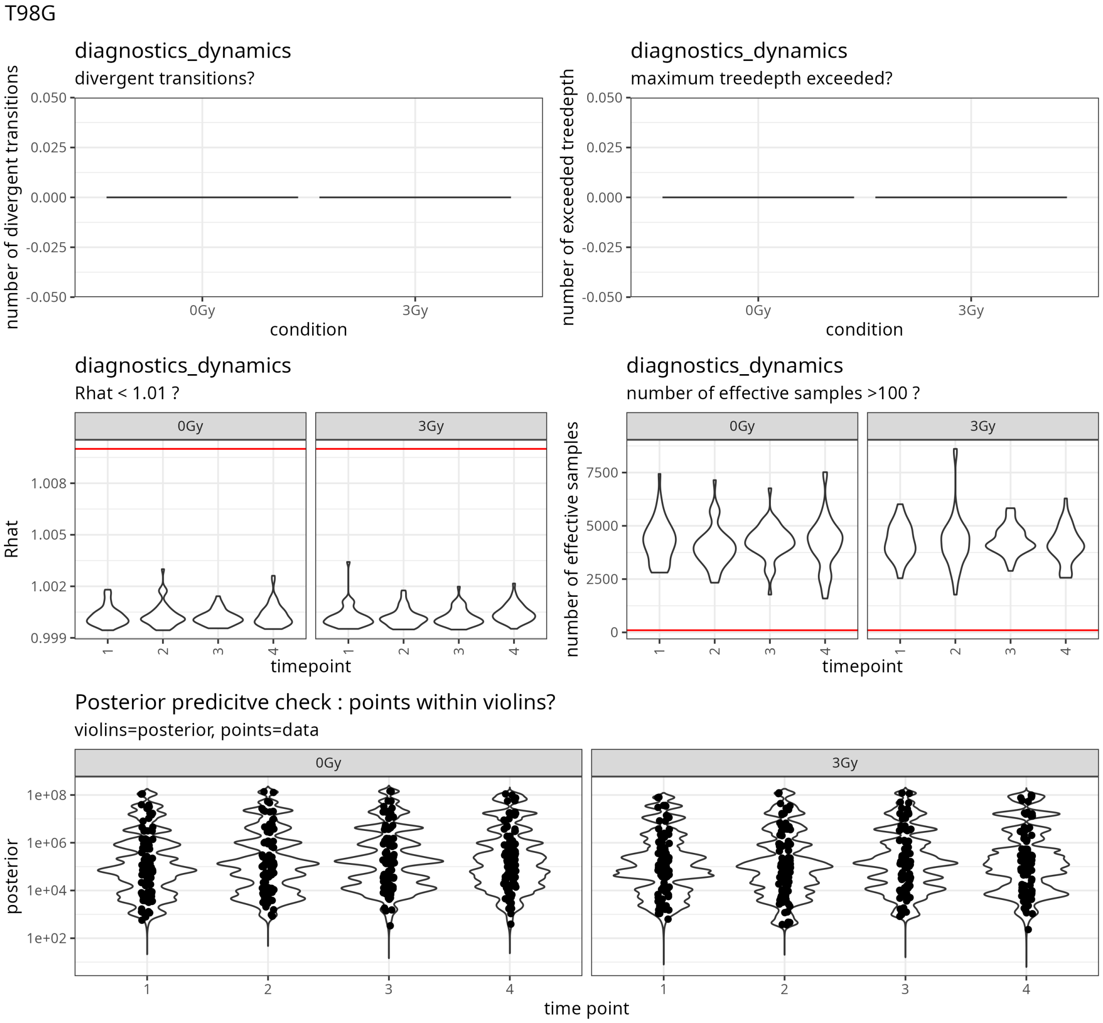


**Fig 11.** Diagnostic criteria and PPC for T98G, visualizations are as implemented in *MetaboDynamics*.

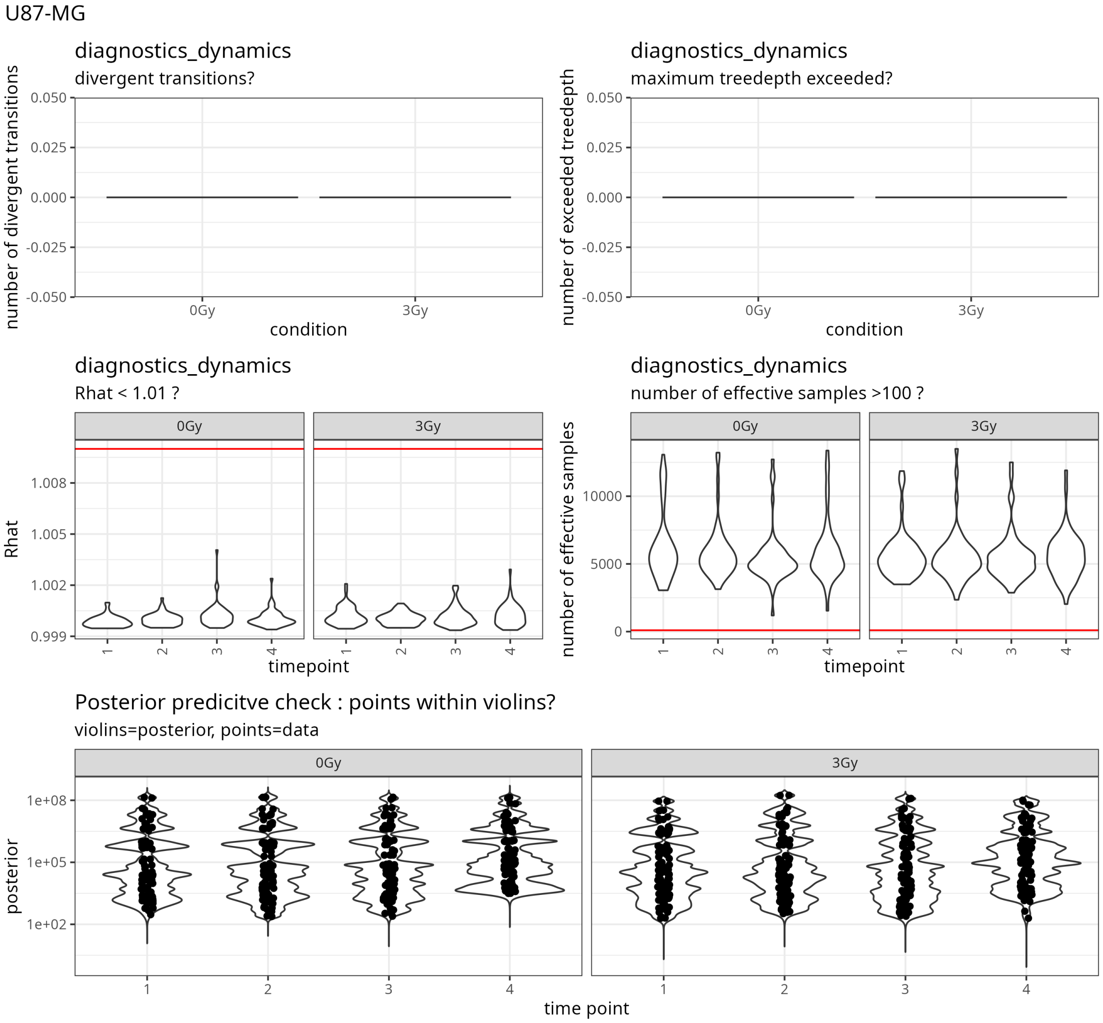



**Fig 12.** Diagnostic criteria and PPC for U87-MG, visualizations are as implemented in *MetaboDynamics*.

#### 4.2 MetaboDynamics: public HepG2 Glucose dataset

*MetaboDynamics* was fitted using the default settings: four Markov chains, 2000 iterations per chain, a target average acceptance probability of 0.95, and a maximum treedepth of 10.

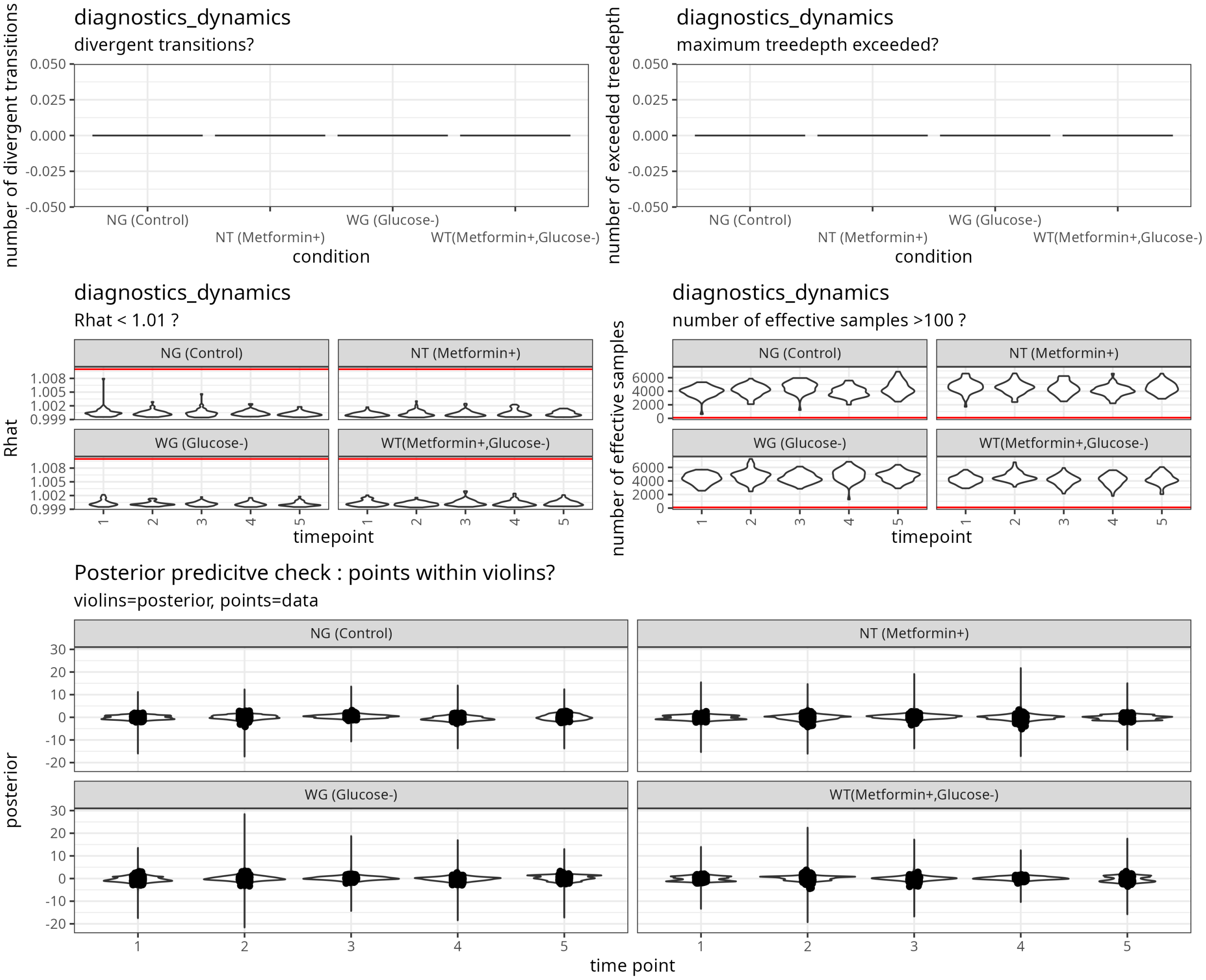


**Fig 13.** Diagnostic criteria and PPC for HepG2 Glucose public data set, visualizations are as implemented in *MetaboDynamics*.

#### 4.3 PPC and diagnostic criteria for model of DSB repair efficiency

The Bayesian model for DSB repair was fitted per cell line with four Markov chains, 1000 iterations per chain, a target average acceptance probability of 0.9, and a maximum treedepth of 10.

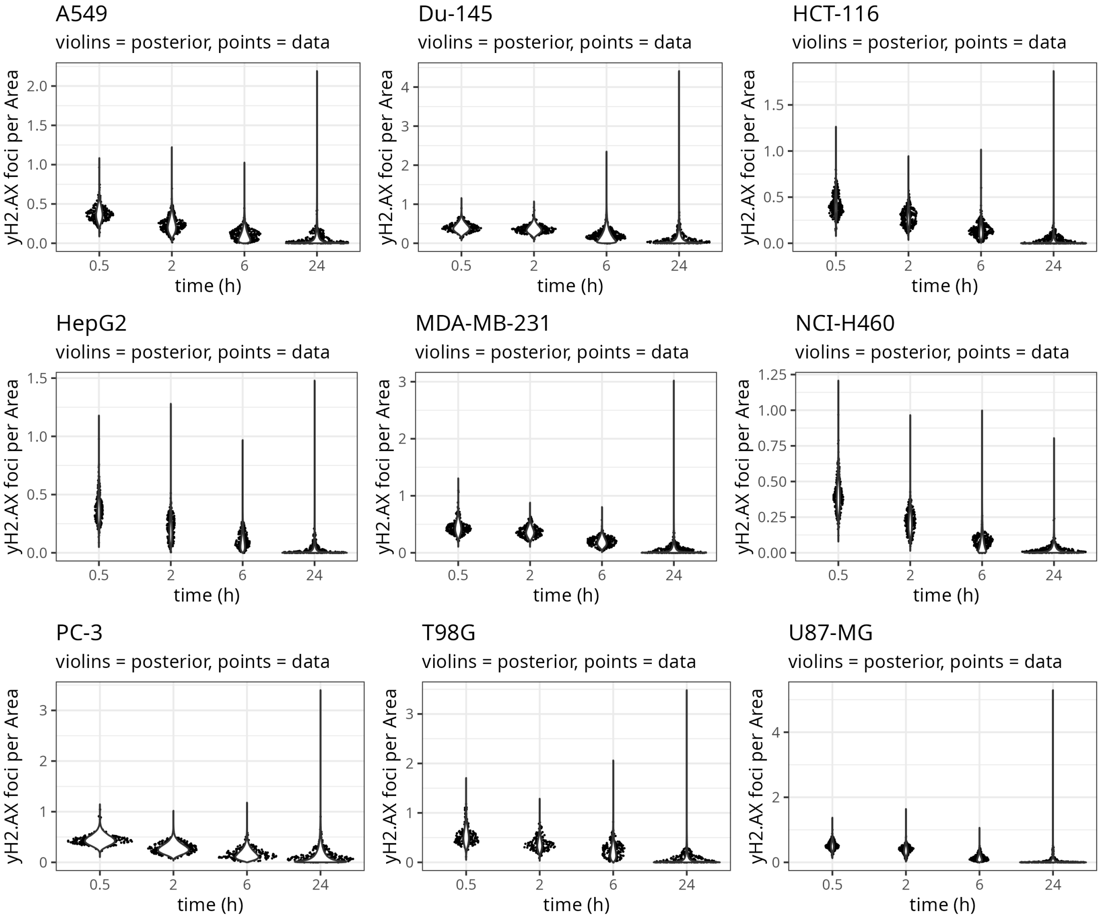


**Fig 14.** PPC of $\gamma$H2AX model, panels are cell lines.
