## Supplementary Information II on MetaboDynamics: Software Modules for "MetaboDynamics: A Bayesian Approach to Quantifying the Plasticity of Longitudinal Metabolite Abundances"

For a complete, step-by-step example including all code and data preprocessing steps, refer to the vignettes in the Bioconductor release of MetaboDynamics.

#### 1 Module 1: Bayesian hierarchical model for robust estimation of mean concentrations

MetaboDynamics implements two models with two options each (i.e. a total of four combinations) for estimating abundances $a$ of metabolite $m$ at time points $t$ under experimental conditions $c$ (see Table 1). All variants return posterior estimates (mean and 95% credible interval) and built-in visualizations for three core outputs: (i) differences in abundance between consecutive time points ($\delta_{mct_1t_2}$) (see Figure 1 A), (ii) metabolite dynamics vectors (MDVs) $\boldsymbol{\alpha}_{mc}$ (see Figure 1 B), and (iii) Euclidean distances between MDVs of the same metabolite across conditions ($d_m$) (see Figure 1 C).

**Model: raw plus cell counts** This model jointly estimates metabolite abundances $a$ and cell counts $y$, enabling full propagation of uncertainty from both sources to posterior distributions of $\boldsymbol{\alpha}_{mc}$, $\delta_{mct_1t_2}$, and $d_m$. Priors for $\mu$, $\lambda$, and $\kappa$ are user-adjustable to reflect experimental conditions (see Bioconductor Vignette *Guide to prior setting*).

Let $a_{imct}$ denote the observed abundance of replicate $i$ of metabolite $m$ at time point $t$ in condition $c$. The model components and options are given in Eq 1.

**Table 1.** Overview of model options in “fit dynamics model” function in *MetaboDynamics*

| | cell counts<br>available | cell counts<br>not available |
|---|---|---|
| n = 2<br><br>or variance is<br>equal for all time<br>points | model<br>*raw plus cell counts*<br><br>model option<br>*sd per condition* | model<br>*scaled log*<br><br>model option<br>*sd per condition* |
| n > 3<br><br>variance is different<br>for all time points | model<br>*raw plus cell counts*<br><br>model option<br>*sd per time point* | model<br>*scaled log*<br><br>model option<br>*sd per time point* |

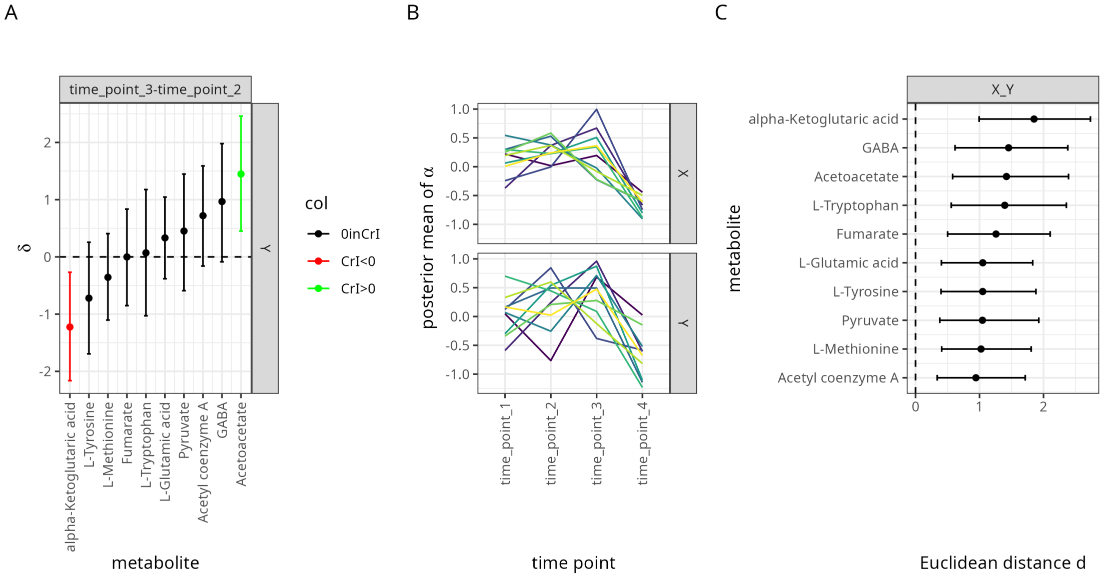


**Fig 1. Built-in visualizations of *MetaboDynamics* for module 1**. Example visualizations for a simulated data set. (A) Difference $\delta$ in metabolite (horizontal axis) abundance (vertical axis) between two consecutive time points (panel), mean and 95% credible interval; (B) Posterior mean of MDVs ($\mathbb{E}[\alpha_{mc} \mid a_{mc}]$), one line per metabolite, one panel per condition. (C) Euclidean distances between MDVs of the same metabolite (vertical axis) across conditions, mean and 95% credible intervals, panel title denotes conditions.

$$
\begin{aligned}
\textbf{modelling of metabolite abundances} & \\
\text{option sd per condition:} & \\
a_{imct} &\sim \mathsf{lognormal}(\mu_{mct}, \sigma_{mc}), \\
\text{option sd per time point:} & \\
a_{imct} &\sim \mathsf{lognormal}(\mu_{mct}, \sigma_{mct}), \\
\text{adjustable prior for } \mu\text{:} & \\
\mu_{mct} &\sim \mathsf{normal}(12, 5), \\
\text{expected abundance on natural scale:} & \\
A_{mct} &= e^{\mu_{mct} + \frac{\sigma_{mct}^2}{2}}, \\
\textbf{modelling of cell counts}\text{:} & \\
y_{ct} &\sim \mathsf{Poisson}(\kappa_{ct}), \\
\text{adjustable prior for } \kappa\text{:} & \\
\kappa_{ct} &\sim \mathsf{exponential}(1 \times 10^{-6}), \\
\textbf{joint modelling of abundances and cell counts}\text{:} & \\
\log A'_{mct} &= \log \left( \frac{A_{mct}}{\kappa_{ct}} \right), \\
\text{scaling and centering:} & \\
z_{\log A'_{mct}} &= \frac{\log A'_{mct} - \langle \log A'_{mc} \rangle}{\mathrm{sd}\,(\log A'_{mc})}.
\end{aligned}
\tag{1}
$$

The metabolite dynamics vector (MDV) $\boldsymbol{\alpha}_{mc}$ for metabolite $m$ under condition $c$ is defined as the vector of $z_{\log A'}$ within one condition:

$$
\boldsymbol{\alpha}_{mc} = \left( z_{\log A'_{mc1}}, z_{\log A'_{mc2}}, \ldots, z_{\log A'_{mcT}} \right) \in \mathbb{R}^T, \quad T \in \mathbb{N}. \tag{2}
$$

Let $\boldsymbol{\alpha}_{m_x}$ be the MDV for metabolite $m$ in condition $x$ and $\boldsymbol{\alpha}_{m_y}$ the MDV for metabolite $m$ in condition $y$, then the distance $d_{mxy}$ between MDVs under these conditions is defined as Euclidean distance

$$d_{mxy} = \|\boldsymbol{\alpha}_{m_x}, \boldsymbol{\alpha}_{m_y}\|. \tag{3}$$

Differences $\delta_{mct_1t_2}$ between two subsequent time points $t_1, t_2$ are computed as:

$$\delta_{mct_1t_2} = z_{\log A'_{mct_2}} - z_{\log A'_{mct_1}}. \tag{4}$$

**Model: scaled log** The *scaled log* model operates on log-transformed metabolite abundances that are centered (mean = 0) and scaled (standard deviation = 1) per metabolite and condition. It is suitable when cell counts are unavailable or when *MetaboDynamics* is used for exploratory analysis of repeated-measures designs (e.g. human or mouse longitudinal studies).

Let $a_i$ denote the scaled and centered log-transformed abundance of metabolite $m$ at time point $t$ in condition $c$. The model has the following options and components:

$$
\begin{aligned}
\text{option sd per condition:} & \\
a_i &\sim \mathsf{normal}(\mu_{mct}, \sigma_{mc}), \\
\text{option sd per time point:} & \\
a_i &\sim \mathsf{normal}(\mu_{mct}, \sigma_{mct}), \\
\text{both options:} & \\
\mu_{mct} &\sim \mathsf{normal}(0, 2), \\
\sigma_{mc} &\sim \mathsf{exponential}(\lambda_m), \\
\lambda_{mc} &\sim \mathsf{exponential}(2).
\end{aligned}
\tag{5}
$$

The metabolite dynamics vector (MDV) $\boldsymbol{\alpha}_{mc}$ for metabolite $m$ under condition $c$ is defined as the vector of $\mu$ within one condition:

$$\boldsymbol{\alpha}_{mc} = (\mu_{mc1}, \mu_{mc2}, \ldots, \mu_{mcT}) \in \mathbb{R}^T, \quad T \in \mathbb{N}. \tag{6}$$

Let $\boldsymbol{\alpha}_{m_x}$ be the MDV for metabolite $m$ in condition $x$ and $\boldsymbol{\alpha}_{m_y}$ the MDV for metabolite $m$ in condition $y$, then the distance $d_{mxy}$ between MDVs under these conditions is defined as Euclidean distance

$$d_{mxy} = \|\boldsymbol{\alpha}_{m_x}, \boldsymbol{\alpha}_{m_y}\|. \tag{7}$$

Differences between two subsequent time points $\delta_{mct_1t_2}$ are computed as:

$$\delta_{mct_1t_2} = \mu_{mct_2} - \mu_{mct_1}. \tag{8}$$

**Model options** Both models offer two hierarchical options for the standard deviation parameter $\sigma$, differing in pooling structure. In model *raw plus counts* the prior for $\lambda$ is adjustable (see Bioconductor Vignette *Guide to prior setting*).

The *sd per condition* option estimates a single standard deviation $\sigma_{mc}$ per metabolite $m$ and condition $c$, assuming constant variability across time points within $c$. The standard deviations are partially pooled across conditions via a shared hyperprior $\lambda_m$ per metabolite, which regularizes estimates and mitigates over- or underfitting in low-replicate settings.

$$
\begin{aligned}
\sigma_{mc} &\sim \mathsf{exponential}(\lambda_m), \\
\lambda_m &\sim \mathsf{exponential}(2).
\end{aligned}
\tag{9}
$$

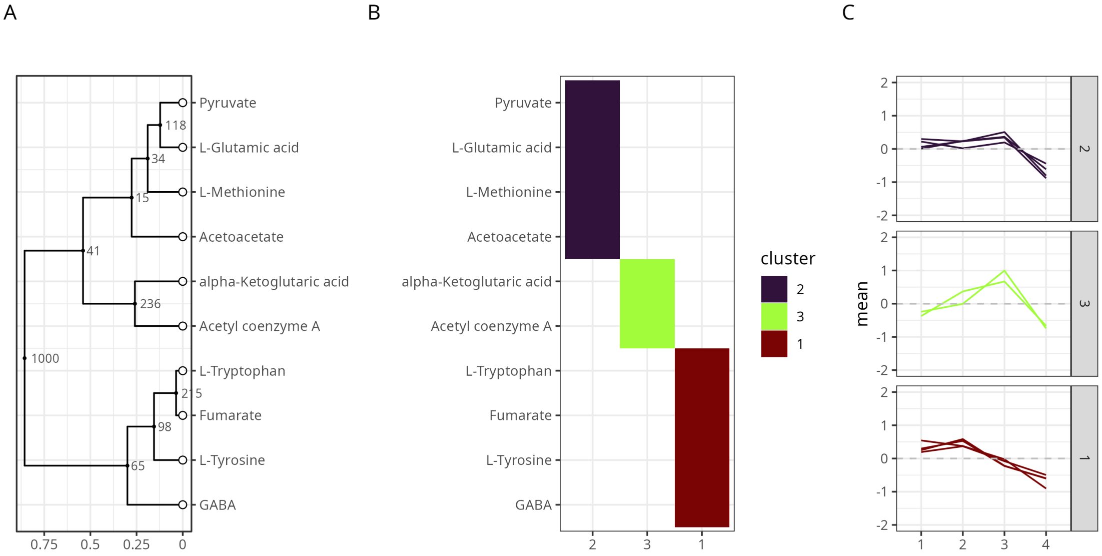


**Fig 2. Built-in visualizations of *MetaboDynamics* for module 2.** Uncertainty-aware clustering with *MetaboDynamics* with 1000 bootstraps from the posterior of MDVs ($p(\boldsymbol{\alpha}_{mc} \mid a_{mc})$) on a simulated data set. Euclidean distances were used as distance metric, and ward.D2 as clustering criterion. (A) Clustering solution of posterior mean of MDVs ($\mathbb{E}[\boldsymbol{\alpha}_{mc} \mid a_{mc}]$), terminal nodes representing metabolites, internal nodes and edges the hierarchical relationship. The number on each internal node indicates the number of bootstrap replicates (out of 100) in which the same clustering partition was recovered when using the posterior mean as input; (B) Splitting of the dendrogram from (A) using *dynamicTreeCut* with *deepSplit = 2*, resulting in a cut at a height of approximately 0.5. The horizontal axis shows cluster annotations; the vertical axis lists individual metabolites. Horizontal axis is cluster annotation, vertical axis metabolites; (C) MDVs (one line per metabolite) in the 3 clusters (3 panels) from (B).

The *sd per time point* option estimates a separate standard deviation $\sigma_m$ for each time point $t$ within condition $c$, allowing for time-varying variability. Standard deviations are partially pooled across time points within each condition per metabolite, but not across conditions.

$$
\begin{aligned}
\sigma_{mct} &\sim \mathsf{exponential}(\lambda_{mc}), \\
\lambda_{mc} &\sim \mathsf{exponential}(2).
\end{aligned}
\tag{10}
$$

### 2 Module 2: Uncertainty-aware clustering of metabolite dynamics vectors

*MetaboDynamics* clusters metabolite dynamics vectors (MDVs) ($\boldsymbol{\alpha}_{mc}$) within each condition $c$, under the hypothesis that functionally related metabolic processes lead to similar patterns of abundance dynamics. To account for uncertainty in MDV estimation, the method compares the clustering solution based on the posterior mean of MDVs to those derived from $B$ bootstrap samples drawn from the posterior distribution, with observed metabolite abundances $a_{mc}$, $p(\boldsymbol{\alpha}_{mc} \mid a_{mc})$.

The concept of bootstrapping clustering solutions from Bayesian posteriors was introduced in the context of phylogenetic trees [1] and is e.g. employed in Kitanovski et al. 2024, 2026 [2,3].

The clustering procedure is as follows:

- Apply agglomerative hierarchical clustering to the posterior mean MDVs: $\mathbb{E}[\boldsymbol{\alpha}_{mc} \mid a_{mc}]$.
- For b=1,…,B, draw a bootstrap sample: $\boldsymbol{\alpha}_{mc}^{(b)} \sim p(\boldsymbol{\alpha}_{mc} \mid a_{mc})$ and compute the corresponding clustering solution from $\boldsymbol{\alpha}_{mc}^{(b)}$.
- For each bootstrap replicate, compare the clustering partition to that of the posterior mean.

- Report the posterior mean-based clustering solution and the number of bootstrap replicates $[0, B]$ that yield identical clustering partition.

The *cluster dynamics* function in *MetaboDynamics* implements a wrapper around hierarchical clustering with user-defined distance and linkage. It supports any distance metric compatible with *dist* and any linkage method supported by *hclust* [4]. The resulting dendrogram (see Figure 2 A) is processed by *dynamicTreeCut* [5] to identify clusters based on a sensitivity threshold set by the user and displayed (see Figure 2 B) alongside with the MDVs that were assigned to the cluster (see Figure 2 C) with built-in visualization (employing the *ggtree* [6] and *ape* [7] package). This enables detection of robust groupings in noisy metabolomics data.

### 3 Module 3: Over-representation analysis of biological function in clusters

*MetaboDynamics* implements a hypergeometric model for over-representation analysis (ORA) to test the hypothesis that clusters of metabolites with similar dynamic profiles are enriched for specific biological functions. The method evaluates whether the number of metabolites in a cluster annotated with a functional module exceeds the expected number.

Let $E_{fi}$ denote the expected number of metabolites annotated with a biological function $f$ in cluster $i$, $S_i$ the size of cluster $i$, $F_f$ the total number of metabolites annotated with biological function $f$, and $N$ the total number of distinct metabolites in the database or annotation file. Under the null hypothesis of random annotation, $E_{fi}$ follows a hypergeometric distribution:

$$E_{fi} \sim \text{Hypergeometric}(N, F_f, S_i). \tag{11}$$

From this hypergeometric distribution 1000 samples are drawn resulting in a posterior distribution of $E_{fi}$, $p(E_{fi} \mid N, F_f, S_i)$.

With $O$ being the number of observed metabolites annotated with a biological function $f$ in cluster $i$ the observed-to-expected ratio (OvE) is defined as:

$$\text{OvE}_{fi} = \frac{O_{fi}}{p(E_{fi} \mid N, F_f, S_i)}. \tag{12}$$

In the resulting posterior distribution $p(\text{OvE}_{fi} \mid O_{fi}, N, F_f, S_i)$ of $\text{OvE}_{fi}$, OvE values $>1$ (i.e. $O_{fi} > E_{fi}$) indicate over-representation, OvE values $<1$ (i.e. $O_{fi} < E_{fi}$) indicate under-representation. From $p(\text{OvE}_{fi} \mid O_{fi}, N, F_f, S_i)$ the median and 95% credible interval are reported.

*MetaboDynamics* provides the option of ORA on pathway and module levels of the KEGG database [8], as well as support for custom annotations, which is helpful because metabolite annotation are sometimes inconsistent across databases [9], and pathway analysis is prone to biases [10]. This flexibility allows researchers to use in-house libraries and ensures that the analysis is not constrained to the KEGG database. *MetaboDynamics* provides built-in visualizatons of ORA results (see Figure 3).

### 4 Module 4: Comparison of dynamics clusters across conditions

To enable comparison of clusters between multiple experimental conditions, *MetaboDynamics* enables comparison clusters on two levels: the similarity of MDVs and the similarity of metabolite composition.

#### 4.1 Similarity of MDVs

The result of uncertainty-aware clustering in module 2 are, under a condition $c$, a number $N_c$ of metabolite clusters $K_{k_c}$ with $k_c \in \{1, 2, \ldots, N_c\}$. To assess the similarity of clusters $k_x$ (from condition $x$) and $k_y$ (from condition $y$), *MetaboDynamics* first computes the posterior mean $\mathbb{E}[\boldsymbol{\alpha}_{mc} \mid a_{mc}]$ for each metabolite $m$ in each of the two clusters $k_x, k_y$. Second, the Euclidean distance for each pair of metabolites $i \in K_{k_x}, j \in K_{k_y}$ (regardless of the identities of $i, j$) is evaluated:

$$d_{ij} = \left\| \mathbb{E}[\boldsymbol{\alpha}_i \mid a_i], \mathbb{E}[\boldsymbol{\alpha}_j \mid a_j] \right\|, \quad \forall i \in K_{k_x}, \forall j \in K_{k_y}. \tag{13}$$

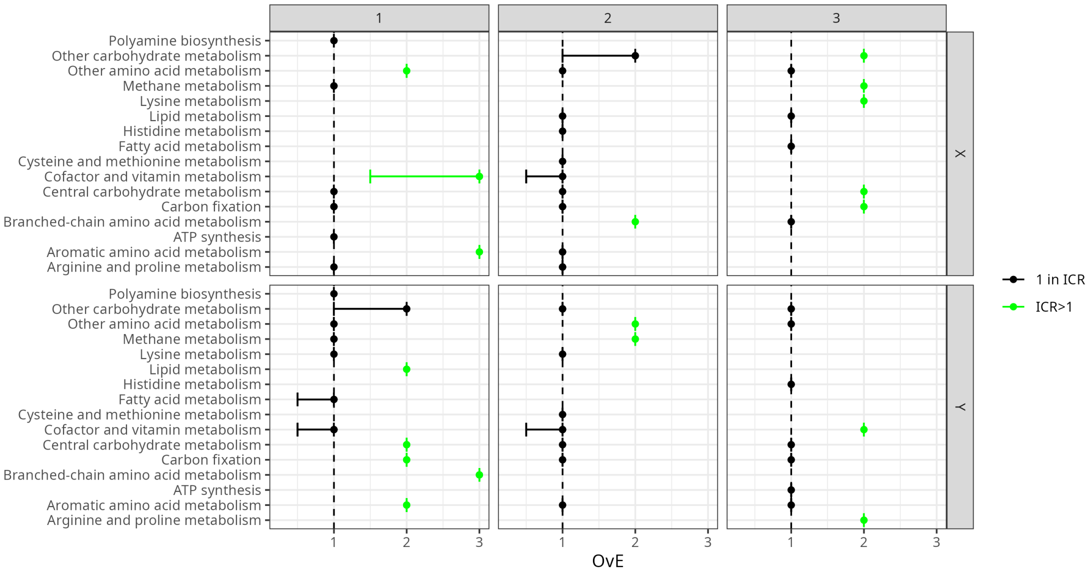


**Fig 3. Built-in visualizations of *MetaboDynamics* for module 3.** Results of ORA with *MetaboDynamics* on a simulated data set, vertical panels denote experimental conditions (here: X, Y), horizontal axis panels are cluster IDs. Within each panel vertical axis lists biological functions, and the horizontal axis show posterior means (dots) and 95% credible intervals of OvEs.

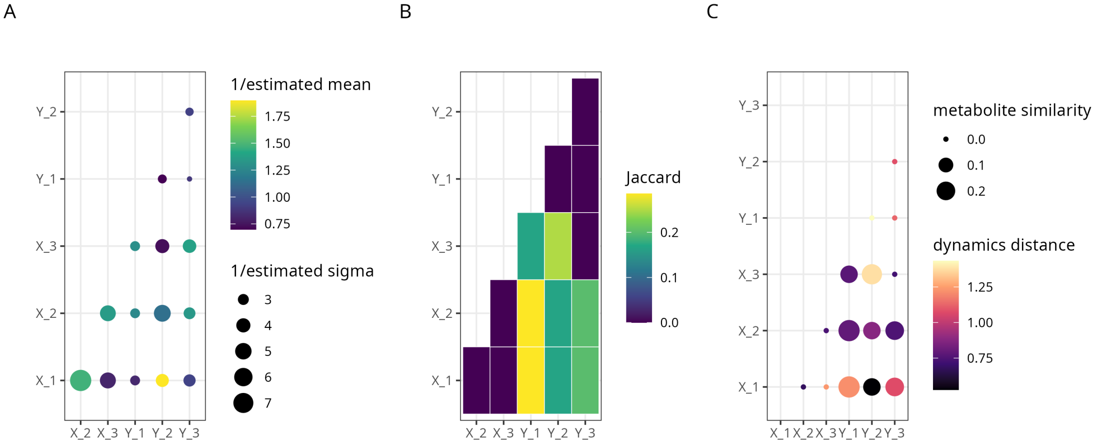


**Fig 4. Built-in visualizations of *MetaboDynamics* for module 4.** Comparison of clusters across conditions with *MetaboDynamics* on a simulated data set. (A) Similarity of MDVs, axis labels are cluster IDs (1, 2, 3) plus experimental conditions (x, y), color denotes the inverse of posterior mean of Euclidean distance between cluster in condition (brighter color means smaller mean Euclidean distances), dot size represents inverse of posterior mean of standard deviations of Euclidean distance (bigger dots mean smaller standard deviations); (B) Similarity of metabolite composition, axis as in (A), brighter colors for higher Jaccard indices, i.e., high similarity of metabolite composition; (C) Joint visualization of results from (A) and (B), axis as in (A), posterior mean of Euclidean distances is denoted as color (i.e., brighter color means larger Euclidean distances), dot size is metabolite similarity (i.e., bigger dots mean higher metabolite similarity). For instance, big bright dots indicate cluster pairs with similar metabolite composition and large differences in MDVs (i.e., large effect of condition), while big black dots are cluster pairs with similar metabolite composition and small differences in MDVs (i.e., no effect of condition).

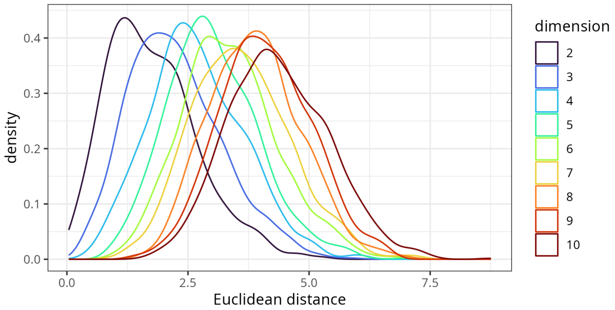


**Fig 5.** Distributions of Euclidean distances for different dimensions of MDVs (one line per dimension), 1000 simulations of n-dimensional vector pairs and resulting Euclidean distances.

This yields a distribution of $d_{ij}$ for each pair of clusters $(k_x, k_y)$. Third, to infer with a Bayesian model the mean Euclidean distance between MDVs in cluster pair $(k_x\, k_y)$, we assume for $d_{ij}$ a normal likelihood with truncated negative support and weakly informative priors:

$$
\begin{aligned}
d_{ij} &\sim \mathsf{normal}^{+}(\mu_{k_x\, k_y}, \sigma_{k_x\, k_y}), \\
\mu_{k_x\, k_y} &\sim \mathsf{normal}^{+}(2, 2), \\
\sigma_{k_x\, k_y} &\sim \mathsf{exponential}(1).
\end{aligned}
\tag{14}
$$

Euclidean distances are strictly positive and theoretically unbounded, but simulations (Figure 5) show that for $\geq 2$ time points, their distribution is approximately symmetric and approximated well by a normal distribution.

*MetaboDynamics* employs a built-in visualization in the form of a heatmap (see Figure 4 A).

#### 4.2 Similarity of metabolite composition

The similarity of metabolite composition between a pair of two clusters $(k_x, k_y)$, one from condition $x$ and one from condition $y$, is assessed using the Jaccard index $J$ [11], defined as the ratio of the number of shared metabolites to the total number of unique metabolites across both clusters:

$$
J_{k_x\, k_y} = \frac{|M_{k_x} \cap M_{k_y}|}{|M_{k_x} \cup M_{k_y}|},
\tag{15}
$$

where $M_{k_x}$ and $M_{k_y}$ denote the sets of metabolite IDs in clusters from conditions $x$ and $y$, respectively. The Jaccard index ranges from 0 (no overlap) to 1 (complete overlap). The Jaccard index is computed directly from the metabolite identities in each cluster, without accounting for uncertainty in cluster and serves as a complementary metric to the similarity of MDVs (built-in visualization see Figure 4 B) to facilitate detection of clusters with similar (little influence of condition on MDVs) or divergent (large influence of condition on MDVs) dynamics but similar metabolite composition across conditions (see Figure 4 C).
